# OGA cleavage and its O-GlcNAcylation regulate caspase activity and cell-fate decisions during apoptosis

**DOI:** 10.64898/2026.12.06.771743

**Authors:** Ao Wang, Matthew Young, Dacheng Fan, Yichong Lao, Ziyong Z. Hong, Chia-Wei Hu, Xuhui Huang, Jiaoyang Jiang

## Abstract

Human O-GlcNAcase (OGA) is the sole enzyme that removes O-linked β-*N*-acetylglucosamine (O-GlcNAc) modifications from thousands of intracellular proteins, placing OGA at a critical intersection of nutrient sensing, stress adaptation, and cell-fate control. Although caspase-3-mediated OGA cleavage was discovered more than a decade ago, its biological function has remained unknown. Here, we identify a metabolically responsive regulatory axis that directly couples O-GlcNAc signaling to apoptotic progression. Rather than inactivating OGA, caspase-3 cleavage at D413 reprograms OGA conformation, substrate selectivity, and subcellular localization while preserving its intrinsic catalytic activity. Computational and solution structural analyses support that cleavage shifts the intrinsically disordered region surrounding D413 toward a more open conformation. In cells, the cleavage fragments remain associated and preferentially accumulate in the nucleus, a localization pattern that may alter OGA’s access to compartment-specific substrates. Thus, proteolysis can spatially and functionally redirect enzyme activity rather than terminate it. We further identify O-GlcNAcylation at S405 as a protective molecular shield that restricts cleavage at the adjacent D413 site, establishing a nutrient- and stress-responsive checkpoint in apoptotic control. Intriguingly, both preventing OGA cleavage and enforcing constitutive cleavage accelerate apoptosis and amplify initiator- and executioner-caspase activation. These findings reveal that OGA functions as a kinetic tuner of apoptosis, with precisely timed cleavage maintaining the O-GlcNAc homeostasis required for an orderly transition from reversible stress adaptation to irreversible apoptotic execution. Conservation of the S405-D413 regulatory motif in metazoan, but not bacterial, OGAs further supports its evolutionary adaptation for complex cell-fate decisions. Together, our findings resolve a longstanding question in OGA biology and establish a broad regulatory principle in which one post-translational modification controls another to integrate metabolic state with proteolytic signaling and cell-fate transitions. This mechanism links glycobiology, metabolism, and cell death while providing a conceptual foundation for function-selective strategies to modulate apoptotic susceptibility in human disease.

## Introduction

Cellular homeostasis relies on the ability of cells to sense their metabolic environment and stress cues to execute appropriate cell fate decisions, including survival or apoptosis^1,2^. A central component of this sensory mechanism is O-linked β-*N*-acetylglucosamine modification (O-GlcNAcylation), a dynamic post-translational modification (PTM) in which a single sugar moiety (GlcNAc) is added to serine or threonine residues of nuclear and cytoplasmic proteins. This modification uses uridine diphosphate *N*-acetylglucosamine (UDP-GlcNAc) as the sugar donor^3,4^. Cellular O-GlcNAc levels fluctuate in response to UDP-GlcNAc concentration, which is generated through the hexosamine biosynthetic pathway (HBP). Because the HBP integrates inputs from several major metabolic pathways to produce UDP-GlcNAc, O-GlcNAcylation serves as a “sensor” for cellular metabolic status^5^. In humans, O-GlcNAc cycling is tightly regulated by a single pair of essential enzymes: O-GlcNAc transferase (OGT), which catalyzes O-GlcNAc addition, and O-GlcNAcase (OGA), which removes the modification^6–9^. Disruption of this balance is a hallmark of several pathologies, particularly cancer and neurodegeneration, in which altered O-GlcNAc signaling can shift the threshold for apoptosis^10^.

Apoptosis, a form of programmed cell death, plays a critical role in normal development and the maintenance of tissue and cellular homeostasis^11^. Apoptosis is executed through two major pathways: the intrinsic mitochondrial pathway and the extrinsic death receptor pathway^12^. The intrinsic pathway is activated by intracellular stress, whereas the extrinsic pathway is triggered by death ligands such as Fas ligand and TRAIL. Both pathways converge on the activation of executioner caspases, particularly caspase-3. Once activated, caspase-3 proteolytically cleaves a specific set of “death substrates” to drive apoptotic progression^13^. Notably, OGA was identified more than a decade ago as a caspase-3 substrate, with a conserved cleavage site at aspartate 413 (D413)^14^. However, the functional significance of OGA cleavage during apoptosis has remained enigmatic.

OGA is a multidomain nucleocytoplasmic protein comprising an N-terminal catalytic domain responsible for O-GlcNAc hydrolysis, a stalk domain, and a C-terminal pseudo-histone acetyltransferase (pHAT) domain^15–18^ (**Fig. 1A**). Although the pHAT domain shares sequence homology with histone acetyltransferases, it lacks the residues required for acetyl-coenzyme A (acetyl-CoA) binding^19^. Despite having no defined consensus recognition motif, OGA regulates thousands of protein substrates involved in diverse biological processes^20,21^. Moreover, emerging evidence links OGA variants to human disease^22,23^. Crystal structures of truncated OGA constructs (e.g., OGA_cryst_) reveal that OGA forms an arm-in-arm homodimer in which the stalk domain of one monomer covers the catalytic domain of the other, forming a substrate-binding cleft (**Fig. 1A**)^24,25^. Notably, the stalk domain contains an intrinsically disordered region (IDR) of approximately 150 amino acids. More recent cryo-EM structures of near-full-length OGA constructs reveal a similar dimeric core; however, most of the IDR remains unresolved, consistent with its high conformational flexibility^18,26^. Within this IDR, serine 405 (S405), the only identified O-GlcNAcylation site on OGA^27,28^, lies just eight residues from the caspase-3 cleavage site at D413. The biological significance of S405 O-GlcNAcylation remains unknown.

**Figure 1.**
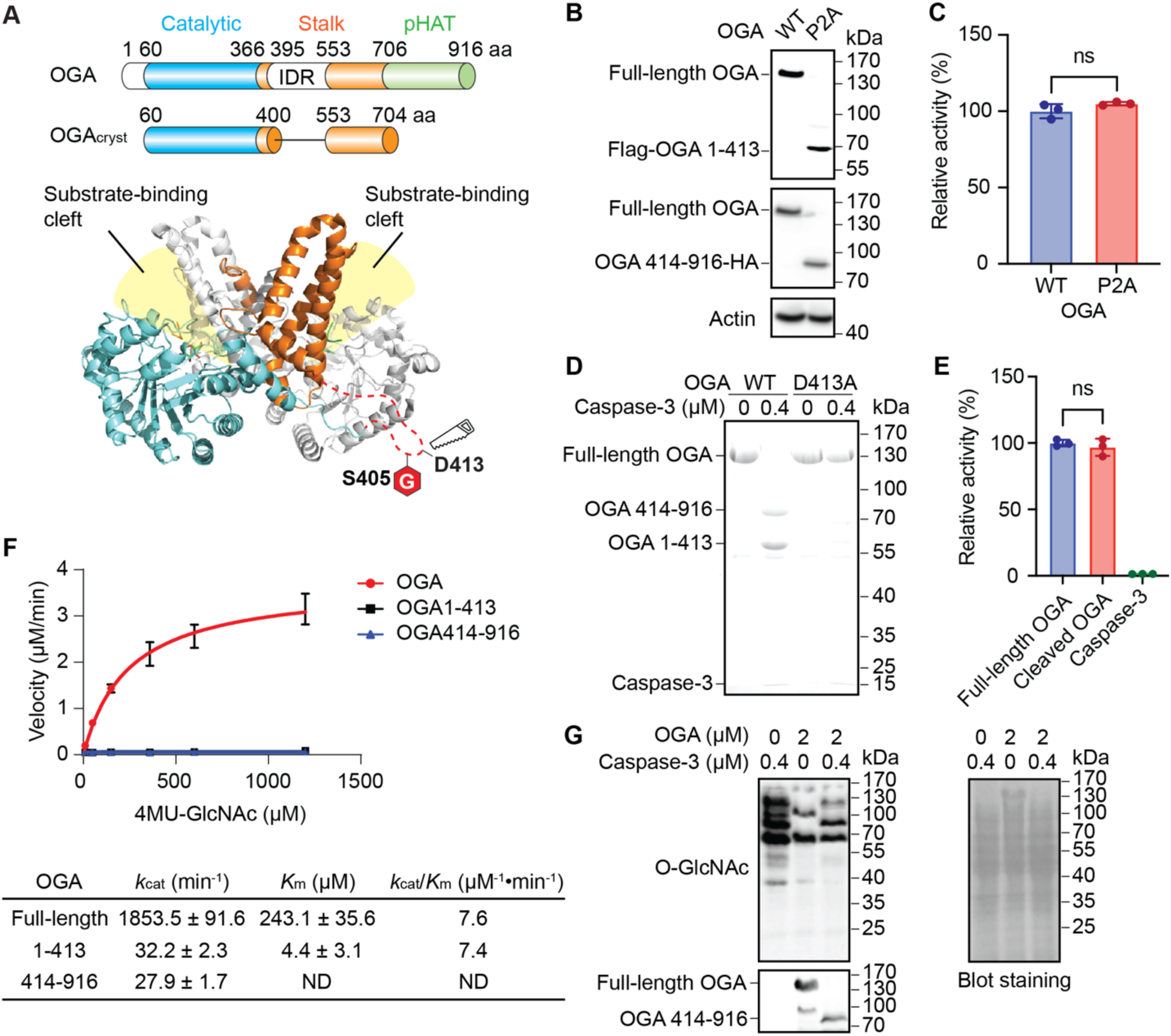
OGA cleavage alters its substrate preference. **A** Top: Domain schematic of full-length OGA and the crystallization construct OGA_cryst_. The catalytic domain, stalk domain, intrinsically disordered region (IDR), and pseudo-histone acetyltransferase (pHAT) domain are shown in cyan, orange, white, and green, respectively. In OGA_cryst_, the IDR in stalk domain was replaced by a short GS linker. Bottom: Structural representation of O-GlcNAcylation at OGA residue S405 and caspase-mediated cleavage at residue D413. The model was generated based on the crystal structure of OGA_cryst_ (PDB: 5VVU). The catalytic and stalk domains of the OGA-α monomer are shown in cyan and orange, respectively, and the IDR is represented by red dashed lines. The OGA-β monomer is shown in gray. Substrate-binding clefts formed at the OGA dimer interface are highlighted in yellow. **B** Western blot analysis of wild-type (WT) and cleavage-mimetic P2A Flag-OGA-HA expression in shOGA Flp-In T-REx 293 cells. **C** Intrinsic enzymatic activities of WT OGA and cleavage-mimetic OGA-P2A in Flp-In T-REx 293 cell lysates, measured using an established fluorogenic assay. Data are presented as mean ± s.d. from three independent experiments. **D** SDS-PAGE analysis of OGA cleavage. Purified WT OGA or cleavage-resistant OGA-D413A was incubated with or without 0.4 µM caspase-3 on ice for 4 h. **E** Relative enzymatic activities of recombinant full-length OGA and caspase-3-cleaved OGA, measured using a fluorogenic assay. Caspase-3 alone served as a negative control. Data are presented as mean ± s.d. from three independent experiments. **F** Kinetic analysis of recombinant full-length OGA, OGA1-413 and OGA414-916 using 4MU-GlcNAc as the fluorogenic substrate. Data are presented as mean ± s.d. from three independent experiments. ND, not detected. **G** Western blot analysis of O-GlcNAc levels in shOGA Flp-In T-REx 293 cell lysates treated with purified OGA that had been preincubated with or without 0.4 µM caspase-3 on ice for 4 h. O-GlcNAcylated proteins were detected using the RL2 antibody. Full-length OGA and the cleaved C-terminal fragment, OGA414-916, were detected using an anti-His-HRP antibody. Red Alert staining of the blot is shown as a loading control. The blots are representative of three independent experiments. *P* values were determined using two-tailed, unpaired Student’s *t*-tests (ns, not significant).

Caspase-mediated cleavage is often assumed to inactivate enzymes and thereby prevent interference with apoptosis. However, many caspase substrates undergo functional reprogramming rather than simple inactivation^29,30^. In the case of OGA, the cleaved fragments remain associated in a stable complex^14^, raising the possibility that OGA remains catalytically active but functionally reprogrammed during apoptosis. In parallel, increasing evidence indicates that O-GlcNAcylation itself influences apoptotic signaling^31^. For instance, O-GlcNAcylation of pro-caspase-8 impedes its cleavage and subsequent activation, thereby attenuating apoptotic induction^32^. Conversely, O-GlcNAcylation can exacerbate apoptosis by inhibiting the phosphorylation and activation of AKT and Bad^33^. However, whether OGA is regulated by its own O-GlcNAcylation, particularly near its caspase cleavage site, remains unknown.

In this study, we demonstrate that OGA cleavage at D413 does not abolish catalytic activity but instead alters OGA substrate preference and subcellular localization, suggesting functional reprogramming of the O-GlcNAc proteome during apoptosis. Importantly, we find that O-GlcNAcylation of OGA at S405 acts as a molecular shield that protects OGA from caspase-3-mediated cleavage at D413 residue. This reciprocal regulation between O-GlcNAcylation and proteolysis reveals a previously unrecognized feedback mechanism that modulates the kinetics of caspase activation and the following apoptotic progression.

## Results

### OGA cleavage alters substrate preference without compromising intrinsic catalytic activity

To investigate the behavior of OGA during apoptosis, we first compared the catalytic activities of full-length and cleaved OGA variants. To mimic caspase-3-cleaved OGA, we leveraged the P2A self-cleaving peptide system^34^, inserting the P2A sequence after the D413 residue to enable stoichiometric co-expression of the cleaved N-terminal fragment (OGA1-413) and C-terminal fragment (OGA414-916) in mammalian cells (**Fig. 1B**). Intrinsic OGA activity was then assessed in lysates from Flp-In T-REx 293 cells overexpressing either wild-type (WT) OGA or OGA-P2A under conditions of endogenous OGA knockdown by shOGA. To correct for background activity, lysates from shOGA Flp-In T-REx 293 cells were measured in parallel and subtracted from the OGA WT and P2A readouts. Notably, OGA cleavage did not significantly affect catalytic efficiency toward the fluorogenic small-molecule substrate analog 4MU-GlcNAc in an established activity assay (**Fig. 1C**)^15^. Consistent with the cellular results, recombinant OGA cleaved *in vitro* by caspase-3 showed no significant change in catalytic efficiency when assayed using the same fluorogenic substrate (**Fig. 1D, E**). In contrast, each isolated cleavage fragment (OGA1-413 or OGA414-916) displayed minimal catalytic activity on its own (**Fig. 1F**), indicating that the cleaved fragments must remain associated to maintain enzymatic function. To determine whether caspase-3 cleavage disrupts OGA assembly or global structure, we next analyzed recombinant cleaved OGA by size-exclusion chromatography coupled with multi-angle light scattering (SEC-MALS). Caspase-3-cleaved OGA eluted as a single peak with a profile similar to that of full-length OGA (**Fig. S1A, B**), and the molecular weight determined by MALS confirmed that cleavage does not cause dissociation of the enzyme. Consistently, small-angle X-ray scattering (SAXS) analysis revealed comparable radii of gyration (*R*_g_) for full-length and cleaved OGA (**Fig. S1C**, **Table S5**), further supporting that cleavage at D413 does not induce major changes in the overall protein fold. Despite preserving intrinsic catalytic activity and global assembly, cleaved OGA resulted in protein-specific changes in deglycosylation patterns when incubated with shOGA cell lysates, rather than causing a uniform increase or decrease in global O-GlcNAc levels (**Fig. 1G**). Together, these findings indicate that proteolytic processing of OGA at D413 preserves the core catalytic activity of the enzyme while altering substrate preference, suggesting functional reprogramming of the O-GlcNAc proteome during apoptosis. Notably, SAXS-derived maximum intramolecular dimension (*D*_max_) values suggest that cleaved OGA may sample a slightly altered conformational space, potentially due to release or increased mobility of the large internal loop that extends away from the catalytic core. This possibility is further supported by the computational analyses described below.

### Cleaved OGA releases the IDR from the catalytic-domain surface

To examine how caspase-3 cleavage of OGA at D413 could alter substrate selection without disrupting the folded core, we performed molecular dynamics (MD) simulations of WT and cleaved OGA. The D413 residue of OGA lies within a 162-residue IDR of the stalk domain, a region that is unresolved in all reported OGA structures and is too large to sample to convergence using all-atom MD. We therefore employed the residue-level coarse-grained CALVADOS 3 force field, which was parameterized to reproduce the conformational ensembles of both disordered and multidomain proteins^35–37^. The simulated constructs comprised residues 1–704 of each monomer. The pHAT domain was excluded because reported cryo-EM structures indicate that it adopts a wide range of positions and lacks a well-defined high-resolution structure suitable for the simulations. Three independent 1.6-µs trajectories were collected for each system, and the radius of gyration (*R*_g_) and maximum intramolecular dimension (*D*_max_) were used to compare their conformational ensembles (**Fig. 2A**, **B**). Relative to WT OGA, cleaved OGA sampled a more expanded ensemble, with *R*_g_ increasing from 4.54 ± 0.22 to 5.18 ± 0.44 nm and *D*_max_ increasing from 18.93 ± 2.02 to 23.84 ± 3.90 nm (**Fig. 2C**, **D**). Both changes were consistent in direction with the SAXS measurements (**Table S5**), indicating that cleavage at D413 causes OGA to adopt a globally more extended conformation. Because the SAXS samples included the pHAT domain, however, the absolute SAXS-derived dimensions also reflect contributions from this additional flexible region and should therefore be interpreted accordingly.

**Figure 2.**
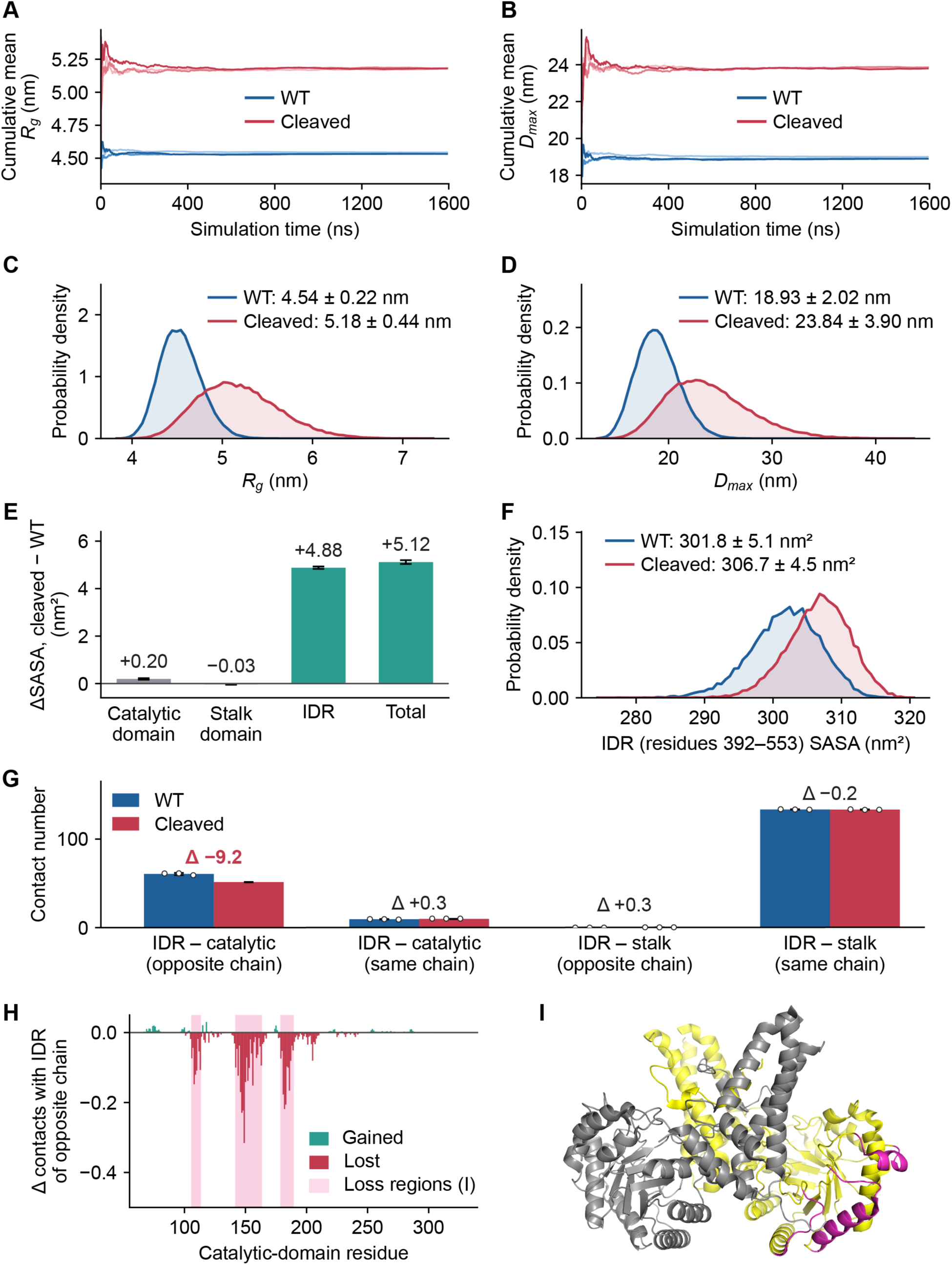
Caspase-3 cleavage at D413 expands OGA and releases the IDR from the catalytic domain of the opposite protomer. Coarse-grained MD simulations (CALVADOS 3) of the WT and caspase-3-cleaved OGA dimer (residues 1–704 of each monomer, without the pHAT domain). Three independent 1.6-µs replicas were run per system. Frames were saved every 80 ps, and the first 8 ns of each trajectory were discarded as equilibration. WT is shown in blue and cleaved OGA in red. **A**, **B** Convergence of the simulations. The cumulative mean radius of gyration (*R*_g_) (**A**) and maximum intramolecular dimension (*D*_max_) (**B**) are plotted against simulation time. Each line is one replica (dark to light shades). **C, D** Probability distributions of *R*_g_ (**C**) and *D*_max_ (**D**), pooled over the three replicas of each system (*n* ≈ 59,700 frames per system). Legend values are mean ± s.d. over frames. **E** Change in solvent-accessible surface area (ΔSASA, cleaved − WT) of the catalytic domain (residues 61–333), the stalk domain (376–391, 554–662 and 686–693), the IDR (392–553) and the whole dimer (Total). Values are summed over both protomers. Bars show the difference between the means of the three replicas, and error bars show the s.e.m. of that difference, propagated from both systems. The regions do not sum to Total because short, unassigned segments (+0.08 nm²) are not shown. **F** Probability distribution of IDR SASA (residues 392–553, summed over both protomers), computed on every fifth frame (*n* ≈ 11,940 frames per system). Legend values are mean ± s.d. **G** Contact number between the IDR and the catalytic or stalk domain of the same chain or the opposite chain. A contact number is the sum, over all residue pairs between the two regions of the trajectory-averaged weight 0.5 − 0.5·tanh [(*r*ij − 1.0 nm)/0.3 nm]. Pairs three or fewer residues apart in sequence are excluded. Both chain-equivalent pairs are summed (for example, IDR_A–catalytic_B plus IDR_B–catalytic_A). Bars show the mean of three replicas ± s.d., open circles show the individual replicas, and Δ gives the change (cleaved − WT). **H** Change in contact number (cleaved − WT) with the opposite-chain IDR for each catalytic-domain residue. Values are summed over all IDR residues and averaged over the two protomers. Teal bars mark gained contacts and red bars mark lost contacts. The shaded bands mark the three regions where loss is concentrated: residues 106–113, 142–163 and 179–189. **I** The three loss regions from (**H**) (magenta), mapped onto the OGA_cryst_ dimer (PDB 5VVU). The two monomers of OGA_cryst_ are shown in grey and yellow.

To define the structural basis of this conformational change, we calculated the solvent-accessible surface area (SASA) of OGA. Cleavage did not measurably alter the SASA of the catalytic or stalk domains, whereas the SASA of the IDR increased from 301.8 ± 5.1 to 306.7 ± 4.5 nm² (**Fig. 2E**, **F**). This increase indicates greater solvent exposure and extension of the IDR after cleavage, consistent with the observed increases in *R*_g_ and *D*_max_. We next quantified contacts between the IDR and the folded domains of the OGA dimer, distinguishing contacts with domains in the same chain from those in the opposite chain. Interestingly, the IDR interacted predominantly with the stalk domain of its own chain and the catalytic domain of the opposite chain. Compared with WT OGA, cleaved OGA exhibited fewer IDR contacts with the catalytic domain of the opposite chain, decreasing from 60.6 ± 1.2 to 51.4 ± 0.1 contacts (**Fig. 2G**). Residue-level analysis showed that this loss of contact was concentrated in three regions of the catalytic domain, encompassing residues 106–113, 142–163, and 179–189 (**Fig. 2H**). In the OGA_cryst_ structure, these regions form a contiguous surface patch (**Fig. 2I**), located approximately 1–3 nm from the catalytic residue D175.

Together, these simulations indicate that cleavage at D413 does not disrupt the OGA dimer or its folded core but instead releases the IDR from a catalytic-domain surface adjacent to the substrate-binding cleft. This conformational change provides a structural explanation for the distinct biochemical effects of OGA cleavage on small-molecule and protein substrates. Hydrolysis of 4MU-GlcNAc, which primarily requires engagement of the catalytic pocket, remains unaffected, whereas recognition of protein substrates is altered because it additionally depends on interactions with the surface surrounding that pocket.

### OGA cleavage promotes nuclear localization

Given the altered substrate preference of cleaved OGA *in vitro*, we next investigated whether cleavage also affects OGA subcellular localization. We used immunofluorescence and confocal microscopy to compare the nuclear localization of WT OGA, which undergoes limited cleavage, with that of the cleavage-resistant D413A mutant and the cleavage-mimetic P2A construct in HeLa cells. Colocalization analysis using Pearson’s correlation coefficient (PCC), a measure of the spatial overlap between OGA and nuclear fluorescence signals, revealed that D413A exhibited lower nuclear localization than both WT OGA and the fully cleaved OGA-P2A complex (**Fig. 3A**, **B**). In contrast, OGA-P2A showed significantly greater nuclear localization than WT OGA and D413A (**Fig. 3A**, **B**). In OGA-P2A-expressing cells, colocalization of the Flag-tagged N-terminal and HA-tagged C-terminal fragments further supported that the cleaved fragments remain associated in cells (**Fig. 3C**). Together, these findings indicate that caspase-3-mediated cleavage promotes OGA nuclear localization. This spatial redistribution may provide an additional layer of cellular regulation by altering OGA access to compartment-specific substrates, complementing the cleavage-induced conformational remodeling that may underline the distinct patterns of substrate engagement and deglycosylation observed *in vitro*.

**Figure 3.**
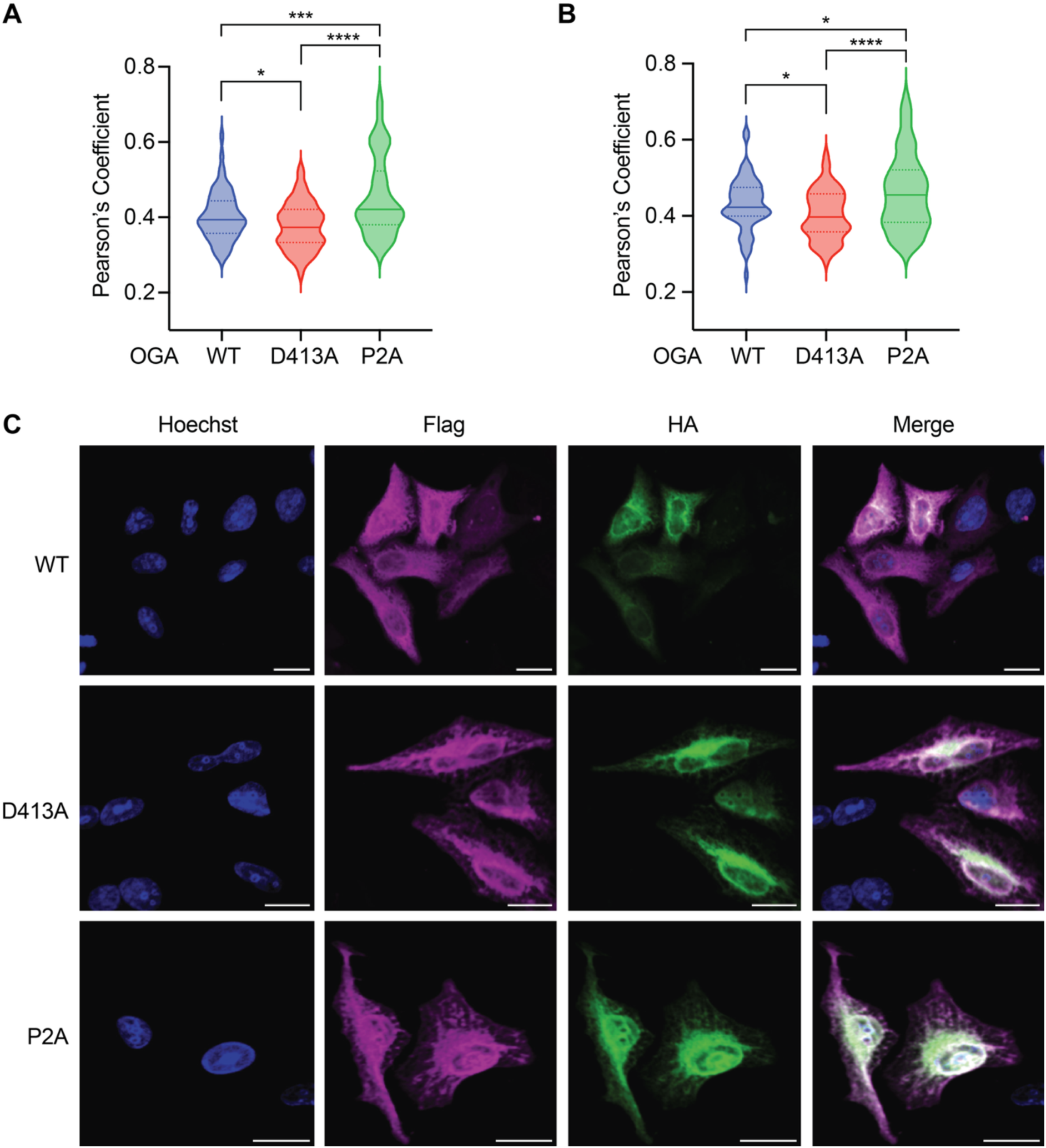
OGA cleavage alters its nuclear localization. **A**, **B** Immunofluorescence analysis of cells expressing WT or mutant Flag-OGA-HA constructs. Nuclear localization of the N- and C-terminal regions of OGA was quantified by calculating Pearson’s correlation coefficients between Hoechst and Flag signals (**A**) and between Hoechst and HA signals (**B**), respectively. A coefficient of 0 indicates no correlation, whereas a coefficient of 1 indicates complete colocalization. Data are presented as mean ± s.d. The numbers of cells analyzed were as follows: WT, *n* = 227; D413A, *n* = 218; and P2A, *n* = 210. *P* values were determined using two-tailed, unpaired Student’s *t*-tests (\**P* < 0.05, \*\**P* < 0.01, \*\*\**P* < 0.001, \*\*\*\**P* < 0.0001). **C** Representative confocal images of cells expressing WT, cleavage-resistant D413A, or cleavage-mimetic P2A OGA constructs. White scale bars, 20 µm.

### O-GlcNAcylation at S405 shields OGA from caspase-3 cleavage

To investigate OGA cleavage in a physiological context, we monitored OGA processing in Flp-In T-REx 293 cells treated with anti-Fas antibody under serum-starvation conditions to induce apoptosis. Endogenous OGA was knocked down and replaced with inducibly expressed WT or cleavage-resistant D413A mutant Flag-OGA-HA (**Fig. S2, S3**). The Flp-In T-REx 293 cell line was used because it enables targeted integration of the gene of interest into the same genomic locus in every cell, thereby allowing precise and comparable control of gene expression. Western blot analysis detected the OGA cleaved N-terminal fragment (1-413 aa, 60 kDa) and the C-terminal fragment (414-916 aa, 72 kDa) within two hours of apoptotic induction in cells expressing WT OGA, but not in cells expressing the D413A mutant (**Fig. 4A**). OGA cleavage increased with longer apoptotic induction. PARP cleavage, a hallmark of apoptosis, was detected at the same time as OGA cleavage. These data suggest that OGA is specifically cleaved at D413 by activated caspase-3 during early apoptosis, coincident with PARP cleavage.

**Figure 4.**
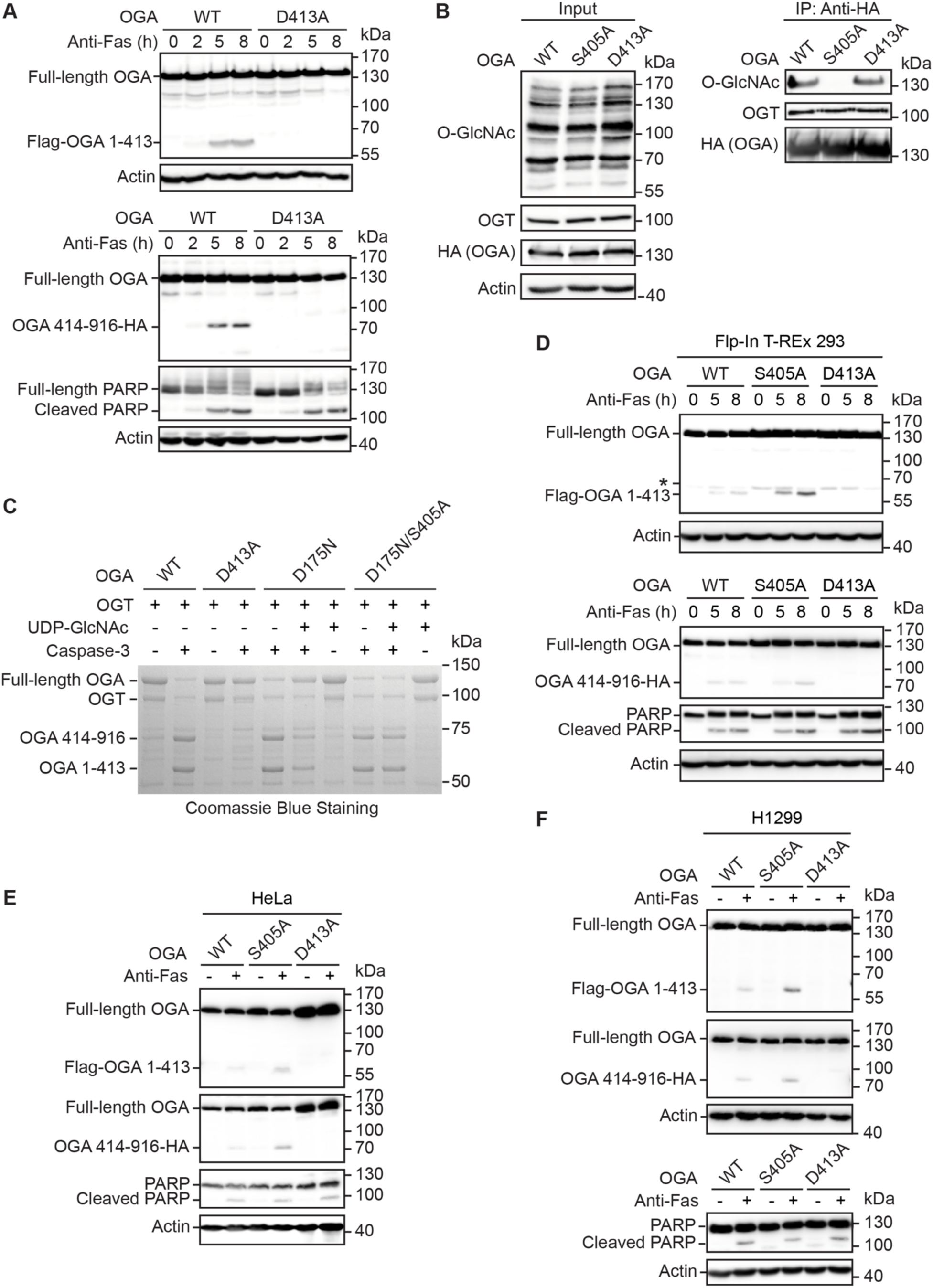
O-GlcNAcylation of OGA at S405 inhibits caspase-3-mediated cleavage at D413. **A** Western blot analysis of OGA cleavage in Flp-In T-REx 293 cells expressing Flag-OGA-HA or Flag-OGA-D413A-HA following knockdown of endogenous OGA. Cells were incubated in serum-free medium for 18 h and then treated with 1.5 µg/mL anti-Fas antibody (clone C236) for the indicated times. The cleaved N-terminal fragment (Flag-OGA1-413) and C-terminal fragment (OGA414-916-HA) were detected using anti-Flag and anti-HA antibodies, respectively. PARP cleavage and actin were analyzed as controls for apoptosis induction and sample loading, respectively. **B** Immunoprecipitation (IP) of Flag-OGA-HA, Flag-OGA-S405A-HA, or Flag-OGA-D413A-HA from Flp-In T-REx 293 stable cell lines following knockdown of endogenous OGA. OGA O-GlcNAcylation was subsequently analyzed by western blot using the CTD110.6 antibody. Cells were treated with 10 µM Thiamet-G for 16 h before harvesting. **C** SDS-PAGE analysis of OGA cleavage *in vitro*. Purified OGA WT, D413A, D175N, or D175N/S405A proteins were glycosylated *in vitro* using OGT and UDP-GlcNAc and then incubated with or without caspase-3 in reaction buffer at 37 °C for 16 h. **D** Western blot analysis of OGA cleavage in Flp-In T-REx 293 cells expressing Flag-OGA-HA, Flag-OGA-S405A-HA, or Flag-OGA-D413A-HA following knockdown of endogenous OGA. Apoptosis induction and western blot analysis were performed as described in panel A. The asterisk indicates nonspecific bands. **E** Western blot analysis of OGA cleavage in shOGA HeLa cells transiently expressing Flag-OGA-HA, Flag-OGA-S405A-HA, or Flag-OGA-D413A-HA. **F** Western blot analysis of OGA cleavage in shOGA H1299 cells transiently expressing Flag-OGA-HA, Flag-OGA-S405A-HA, or Flag-OGA-D413A-HA. Blots are representative of three independent biological replicates for each experiment.

OGA is O-GlcNAcylated at S405, which is located only eight residues upstream of the D413 cleavage site. To determine whether this modification regulates OGA cleavage, we generated a glycosylation-deficient S405A mutant. For direct comparison, we similarly generated a Flp-In T-REx 293 stable cell line that inducibly expresses Flag-OGA-S405A-HA while endogenous OGA is simultaneously knocked down (**Fig. S3**). To evaluate O-GlcNAcylation levels, each OGA variant (i.e., WT, S405A, and D413A) was immunoprecipitated from whole-cell lysates of the corresponding cell line using an anti-HA antibody. The eluted OGA variants, their O-GlcNAcylation levels, and associated OGT protein were then analyzed by western blot (**Fig. 4B**). Comparable O-GlcNAcylation was readily detected on WT OGA and the D413A mutant. In contrast, the S405A mutation abolished O-GlcNAcylation of OGA without affecting cellular OGT expression or global O-GlcNAcylation levels. Immunoprecipitation (IP) followed by western blot further showed that OGA forms a complex with OGT. Interestingly, loss of O-GlcNAcylation on OGA did not disrupt its association with OGT (**Fig. 4B**).

Next, to determine whether O-GlcNAcylation directly regulates OGA cleavage, we introduced the catalytically deficient D175N mutation into WT OGA and OGA-S405A constructs to prevent self-catalyzed removal of O-GlcNAc. OGA-D413A served as a cleavage-resistant control and was not coupled with D175N. To validate O-GlcNAcylation at OGA S405, the OGA-D175N and OGA-D175N/S405A variants were expressed in *E. coli*, purified, and incubated with purified OGT and UDP-GlcNAz, a UDP-GlcNAc analog containing an azide handle on the *N*-acetyl group that can be accommodated by OGT. Following *in vitro* glycosylation, the reactions were subjected to click chemistry with an alkyne-fluorophore and analyzed by SDS-PAGE to visualize glycosylation via in-gel fluorescence. Robust fluorescent labeling was observed for OGA-D175N but not for OGA-D175N/S405A, supporting successful glycosylation of OGA at S405 under *in vitro* conditions (**Fig. S4**). Quantification relative to the fluorescent intensity of an alkyne-fluorophore standard estimated that the stoichiometry of O-GlcNAcylation on OGA-D175N was ∼16%, comparable to the reported O-GlcNAcylation level of endogenous OGA in embryonic neuronal cells^28^. Although the *in vitro* reaction did not fully glycosylate OGA, this partial modification likely better approximates physiological O-GlcNAcylation levels in mammalian cells. To assess the effect of O-GlcNAcylation on OGA cleavage, WT, D175N, D175N/S405A, and D413A OGA proteins were incubated with caspase-3 and OGT in the presence or absence of the sugar donor UDP-GlcNAc. SDS-PAGE analysis of the reaction products showed that caspase-3-mediated cleavage of OGA-D175N was suppressed in the presence of UDP-GlcNAc, whereas cleavage of OGA-D175N/S405A was not affected (**Fig. 4C**). Quantification of band intensities indicated that ∼16% O-GlcNAcylation at OGA S405 was sufficient to block ∼30% of caspase-3 cleavage at D413. These data demonstrate that O-GlcNAcylation of OGA at S405 can directly prevent caspase-3-mediated cleavage at D413 *in vitro*.

To test if the same mechanism operates in cells, we stably expressed Flag-OGA-HA WT, S405A, or D413A in Flp-In T-REx 293 cells with simultaneous knockdown of endogenous OGA, followed by serum starvation and apoptotic induction as described above. As expected, western blot analysis detected significantly increased OGA cleavage in cells expressing the S405A mutant, indicating that O-GlcNAcylation at S405 protects OGA from caspase-3-mediated cleavage during apoptosis in Flp-In T-REx 293 cells (**Fig. 4D**). This protective effect was further validated in additional cell lines, including HeLa and H1299 cells, in which the S405A mutant consistently displayed increased OGA cleavage following apoptotic stimulation (**Fig. 4E**, **4F**, and **S5**). Collectively, these results demonstrate that O-GlcNAcylation at S405 shields OGA from caspase-3 cleavage at D413 both *in vitro* and in cells.

### OGA cleavage regulates the progression of apoptotic cell death

O-GlcNAcylation is closely involved in the regulation of apoptosis. Because OGA is the sole enzyme responsible for O-GlcNAc removal, we sought to determine how OGA cleavage affects cell death and survival dynamics during apoptosis. To this end, we assessed the viability of Flp-In T-REx 293 cells expressing WT or mutant OGA variants, including S405A and D413A, before and after apoptosis induction. In the absence of apoptotic stimulation, all cell lines exhibited comparable viability (**Fig. 5A**). Following apoptosis induction, cell viability was normalized to the corresponding untreated control group. Notably, OGA cleavage significantly reduced cell death during apoptosis in Flp-In T-REx 293 cells, as WT OGA- and S405A-expressing cells showed markedly higher viabilities than D413A-expressing cells after anti-Fas treatment (**Fig. 5B**). We further compared the viability of cells expressing OGA-WT or OGA-P2A before and after apoptosis induction (**Fig. 5C**, **D**). Surprisingly, similar to the uncleavable OGA-D413A mutant, the fully cleaved OGA-P2A variant decreased the viability of Flp-In T-REx 293 cells by 32%. To monitor apoptotic kinetics in live cells, we combined Annexin V staining with BOBO-3 iodide exclusion, allowing early apoptotic cells to be distinguished from late apoptotic and necrotic populations. Consistent with the viability assays, apoptosis was significantly increased in cells expressing OGA-D413A or OGA-P2A compared to cells expressing WT OGA after anti-Fas treatment (**Fig. 5E**, **F**). Notably, OGA-P2A-expressing cells exhibited even higher levels of apoptosis than OGA-D413A-expressing cells in response to apoptotic stimulation, whereas baseline viability was comparable among WT OGA- and mutant OGA-expressing cells. These results indicate that either complete or absent OGA cleavage accelerates apoptosis.

**Figure 5.**
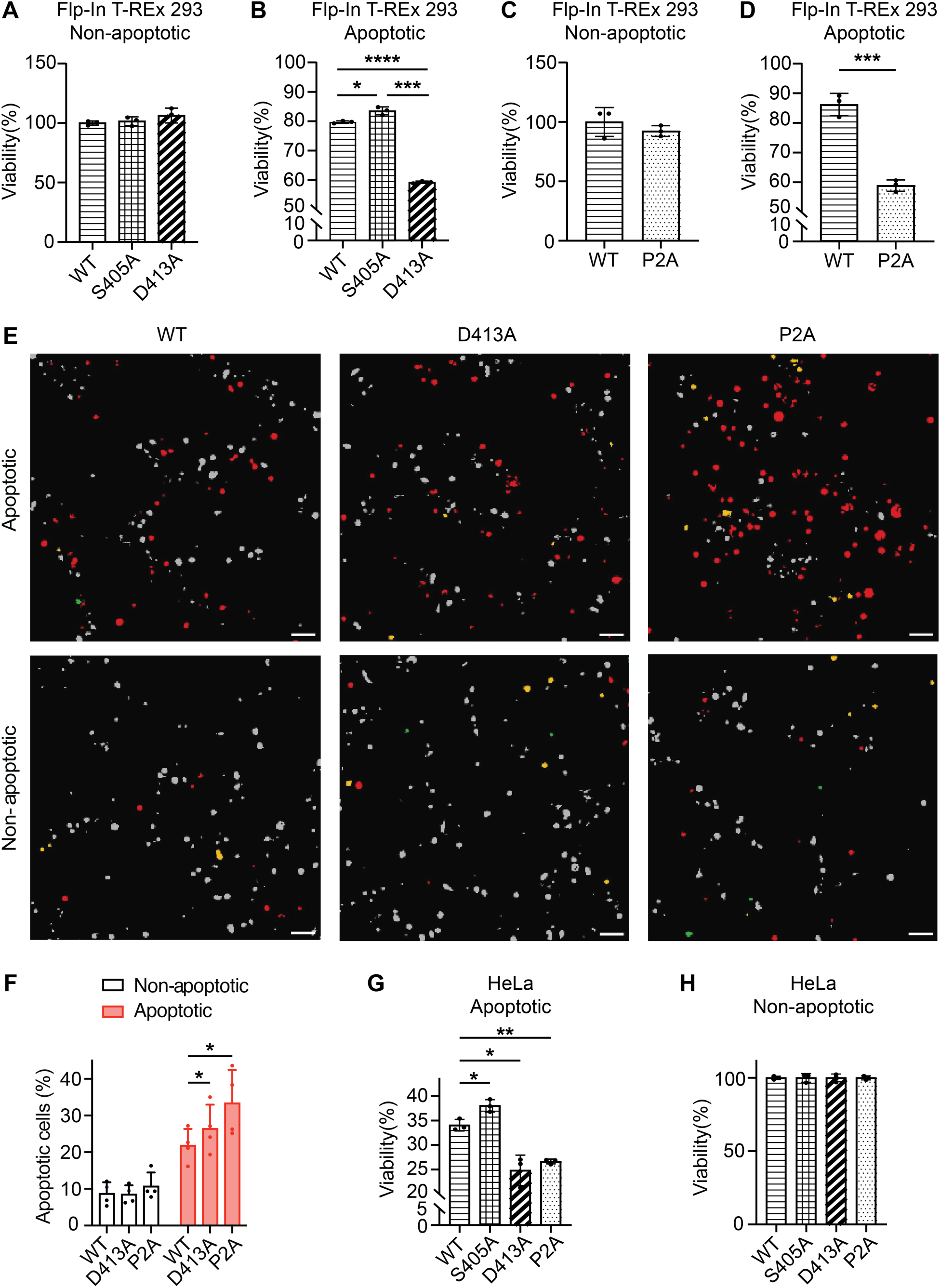
OGA cleavage regulates cell death during apoptosis. **A**, **B** Viability of Flp-In T-REx 293 cells expressing Flag-OGA-HA, Flag-OGA-S405A-HA, or Flag-OGA-D413A-HA following knockdown of endogenous OGA, without (**A**) or with (**B**) apoptosis induction. **C**, **D** Viability of Flp-In T-REx 293 cells expressing WT OGA or the cleavage-mimetic P2A construct following knockdown of endogenous OGA, without (**C**) or with (**D**) apoptosis induction. Data are presented as mean ± s.d. of three independent biological replicates. *P* values were determined using a one-tailed unpaired Student’s *t*-test. **E** Representative high-content live-cell images of Flp-In T-Rex 293 cells expressing WT OGA, D413A, or the cleavage-mimetic P2A construct following knockdown of endogenous OGA, with (top) or without (bottom) apoptosis induction by treatment with anti-Fas antibody for 6 h. Cells were pre-labeled with CFSE (white) to identify live cells, Annexin V-Alexa Fluor 647 (red) to identify early apoptotic cells, and BOBO-3 iodide to identify late apoptotic (orange) and dead (green) cells. White scale bars, 50 µm. **F** Quantification of apoptotic cells, expressed as the percentage of Annexin V-positive cells among the total live cell population. Data are presented as mean ± s.d. of four independent biological replicates. *P* values were determined using a one-tailed paired Student’s *t*-test. **G**, **H** Viability of HeLa cells expressing WT OGA, S405A, D413A, or the cleavage-mimetic P2A construct following knockdown of endogenous OGA, with (**G**) or without (**H**) apoptosis induction. Data are presented as mean ± s.d. of three independent biological replicates. *P* values were determined using one-way ANOVA (\**P* < 0.05, \*\**P* < 0.01, \*\*\**P* < 0.001, \*\*\*\**P* < 0.0001).

The regulatory role of OGA cleavage was further validated in HeLa cells, in which the D413A and P2A variants similarly reduced cell viability by 27% and 22%, respectively, following apoptotic induction (**Fig. 5G**, **H**). Collectively, these findings indicate that OGA cleavage functions as a conserved regulatory mechanism controlling the balance between cell death and survival across distinct cell types. Our data support a refined model where both insufficient and excessive OGA cleavage promote apoptotic cell death, suggesting that the extent and timing of OGA cleavage must be precisely calibrated to maintain cellular homeostasis during stress.

### OGA cleavage modulates the activation of executioner and initiator caspases

Having shown OGA cleavage influences cell fate decisions during apoptosis, we next asked whether these phenotypic effects are mediated through modulation of caspase proteolytic cascades. To this end, we evaluated the activity of the executioner caspase-3 in Flp-In T-REx 293 stable cell lines with inducible expression of OGA WT, D413A, or the cleavage-mimetic OGA-P2A construct, with endogenous OGA knockdown. Notably, both the cleavage-resistant OGA-D413A mutant and the cleavage-mimetic OGA-P2A variant significantly potentiated caspase-3 activity during apoptosis (**Fig. 6A**).

**Figure 6.**
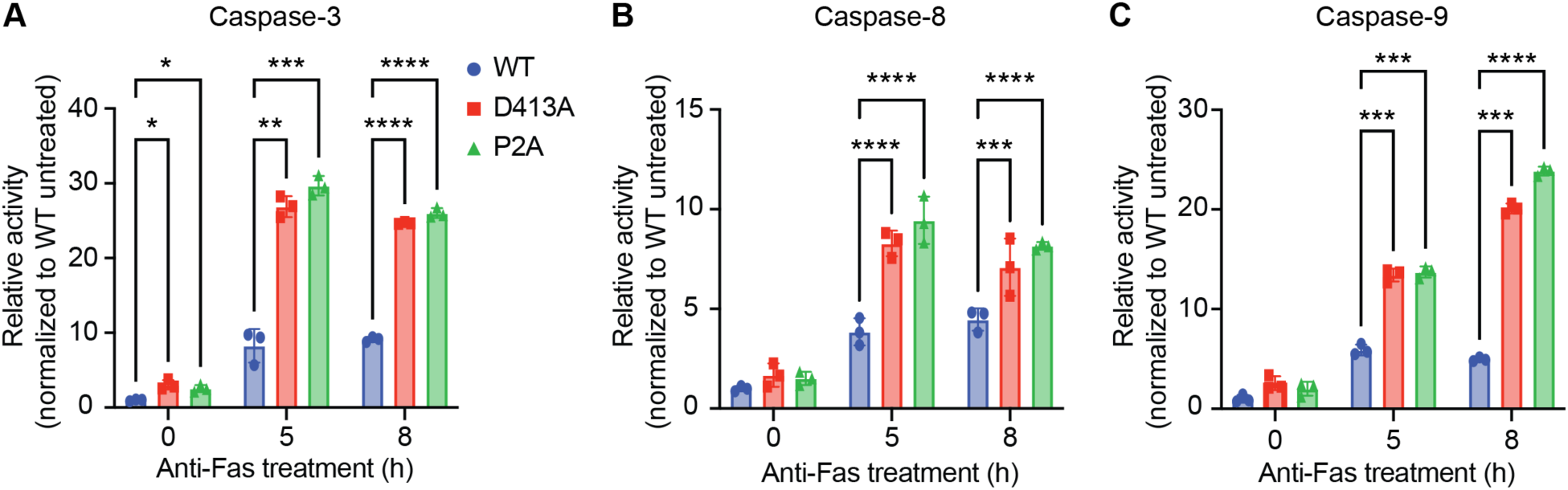
OGA cleavage modulates caspase activity during apoptosis. Flp-In T-REx 293 cells expressing OGA WT (blue), the cleavage-resistant D413A mutant (orange), or the cleavage-mimetic P2A (green) construct following knockdown of endogenous OGA were serum-starved and treated with anti-Fas antibody for the indicated times to induce apoptosis. Relative activities of caspase-3 (**A**), caspase-8 (**B**), and caspase-9 (**C**) in cell lysates were determined using substrates Ac-DEVD-AMC, Ac-IETD-AMC, and Ac-LEHD-AMC, respectively. Data are presented as mean ± s.d. of three independent replicates. *P* values were determined using a one-tailed, unpaired Student’s *t*-test (\**P* < 0.05, \*\**P* < 0.01, \*\*\**P* < 0.001, \*\*\*\**P* < 0.0001).

To determine which apoptotic signaling pathways are affected by OGA cleavage status, we next measured the activities of caspase-8 and caspase-9, the respective initiator caspases of the extrinsic and intrinsic apoptotic pathways (**Fig. 7**). Like the effects observed for caspase-3, both cleavage-resistant OGA-D413A and cleavage-mimetic OGA-P2A markedly enhanced the activities of caspase-8 and caspase-9 (**Fig. 6B**, **C**). These results suggest that OGA cleavage status functions as a global modulator of apoptotic signaling, affecting both extrinsic and intrinsic pathways in Flp-In T-REx 293 cells. These findings were further supported by experiments in HeLa and H1299 cells, in which transient expression of the OGA variants following endogenous OGA knockdown produced comparable patterns of caspase-3, −8, and −9 hyperactivation (**Fig. S6**).

**Figure 7.**
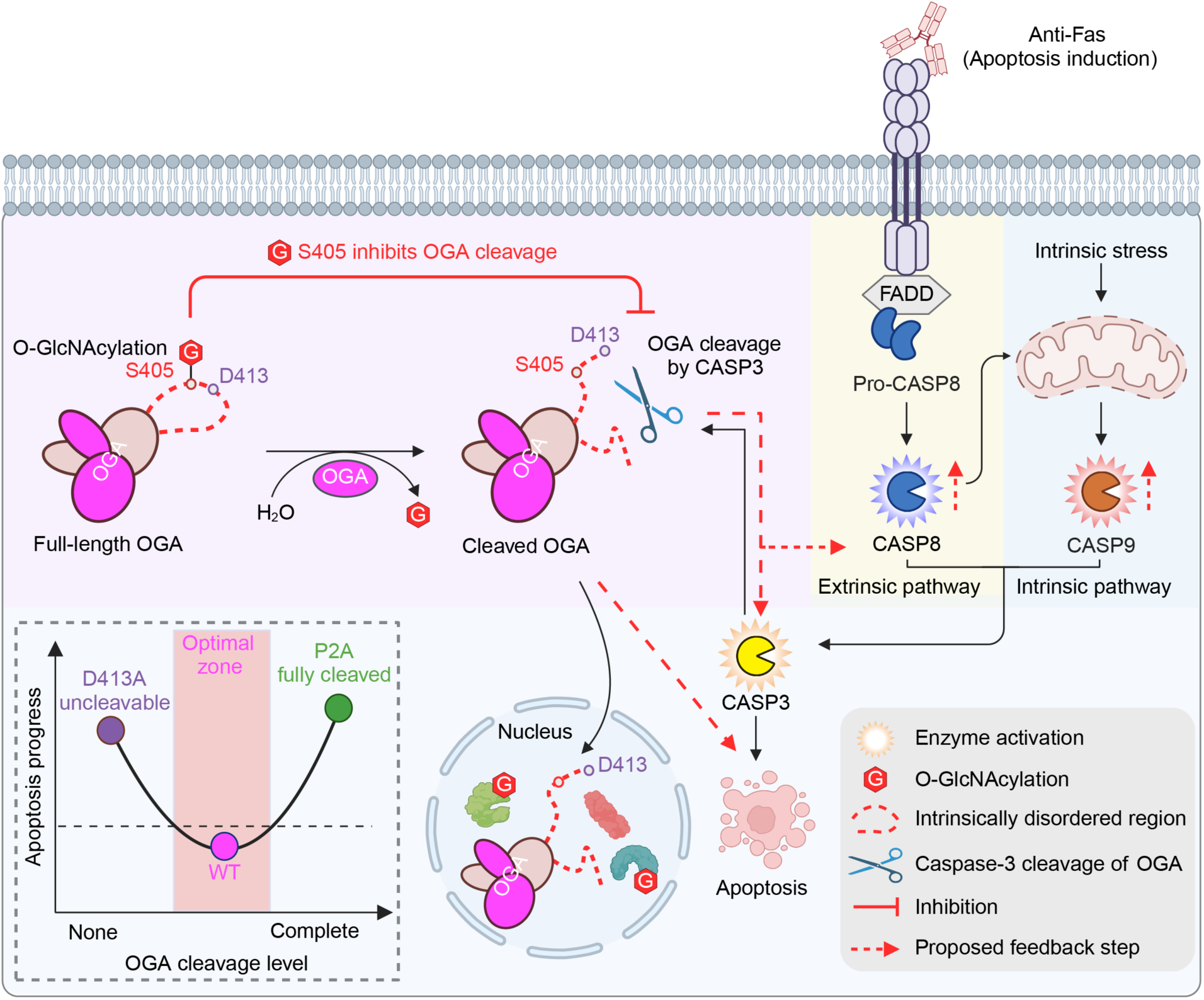
Proposed working model illustrating how OGA cleavage and O-GlcNAcylation modulate caspase activity and apoptotic progression. O-GlcNAcylation of OGA at S405 restricts caspase-3-mediated cleavage at D413. Although cleavage preserves OGA’s intrinsic catalytic activity, it remodels the enzyme’s conformation, protein deglycosylation profile, and subcellular localization, thereby altering substrate accessibility and preference. Notably, perturbing OGA cleavage in either direction, by preventing cleavage (D413A) or mimicking constitutive cleavage (P2A), increases caspase activity and apoptotic susceptibility. **Insert**: Proposed non-linear relationship between OGA cleavage and susceptibility to apoptosis.

Collectively, these data indicate that although OGA cleavage occurs downstream of initial caspase activation, the presence or absence of specific OGA cleavage products feeds back to amplify the activities of caspase-3, −8, and −9 (**Fig. 7**). This regulatory loop positions OGA as a critical determinant of the threshold and progression of the apoptotic program.

## Discussion

Our study identifies a previously unrecognized mechanism by which O-GlcNAc signaling governs apoptotic progression, revealing OGA as a direct molecular interface between metabolic state and cell-fate transitions. Caspase-3-mediated cleavage of OGA at D413 preserves intrinsic catalytic competence while altering OGA conformation, subcellular localization, and substrate preference. We further demonstrate that O-GlcNAcylation at S405 protects OGA from cleavage, establishing a metabolically responsive checkpoint that modulates both intrinsic and extrinsic apoptotic pathways. This work provides three major conceptual advances. First, it defines a distinct paradigm of proteolytic regulation in which caspase cleavage spatially and functionally reprograms an enzyme without abolishing or directly enhancing its catalytic activity. This mechanism differs fundamentally from the canonical activation of MST1, ROCK1, and PKCδ, in which caspase-3 removes autoinhibitory domains to release fragments with increased catalytic activity^29,38–40^. In contrast, the two OGA cleavage fragments remain associated and retain catalytic activity comparable to that of full-length OGA, yet acquire altered conformational, spatial, and substrate-selective properties. OGA therefore exemplifies a previously underappreciated mode of caspase signaling in which proteolysis rewires enzyme function by changing molecular context rather than catalytic capacity. Second, it identifies a metabolically responsive checkpoint in apoptosis: O-GlcNAcylation at S405 directly controls cleavage at D413, thereby coupling nutrient- and stress-sensitive signaling to the apoptotic execution machinery. Third, it establishes a revised model of OGA as a kinetic tuner, rather than a simple positive or negative regulator, of apoptosis. The observation that both insufficient and excessive OGA cleavage enhance apoptotic susceptibility indicates that an optimal degree of cleavage is required for the orderly progression of cell death. Collectively, these findings expand the established functions of both OGA and caspase-mediated proteolysis and position OGA as a critical integrator of metabolic sensing, proteolytic signaling, and cell-fate determination.

### The S405-D413 axis: An evolutionarily conserved checkpoint

OGA was first identified as a caspase-3 substrate by the Hart group^14^, but the functional consequences of its cleavage remained unclear. Our findings show that the intrinsically disordered region of OGA, containing both the S405 O-GlcNAcylation site and the D413 cleavage site, functions as a regulatory hub. Notably, both residues are highly conserved among metazoans but absent from bacterial homologs^15,24,41–43^ (**Fig. S7**), suggesting that this regulatory axis evolved to support the complex signaling requirements of multicellular organisms.

S405 is a major O-GlcNAcylation site on OGA^27,28^, and perturbation of this region can affect OGA stability^44^. We now show that O-GlcNAcylation at S405 acts as a molecular shield against caspase-3 cleavage at D413. By preserving full-length OGA during early, potentially reversible stages of stress, this modification may help maintain an O-GlcNAc landscape that supports cell survival and recovery. With sustained apoptotic signaling, loss of this shield may increase OGA processing and facilitate irreversible commitment to cell death. The S405-D413 axis therefore provides a direct mechanism through which metabolic state can influence apoptotic progression.

### OGA cleavage as a kinetic tuner of apoptosis

A central finding of our study is that cell survival requires an optimal window of OGA cleavage (**Fig. 7**). Both cleavage-deficient and constitutively cleaved OGA accelerate apoptosis and enhance initiator and executioner caspase activation, demonstrating that cleavage does not simply promote or suppress apoptosis. Instead, its timing and extent must be precisely controlled. We propose that limited cleavage during early apoptosis produces a catalytically active OGA complex that translocates to the nucleus and engages a distinct set of substrates involved in cell-fate decisions. During sustained stress, progressive loss of the S405 O-GlcNAc shield may permit further OGA processing and promote irreversible apoptotic commitment. Preventing cleavage may impede timely OGA reprogramming, whereas constitutive cleavage may trigger this state prematurely. Both perturbations disrupt the O-GlcNAc homeostasis needed for an orderly transition from stress adaptation to apoptotic execution, lowering the threshold for caspase activation. OGA cleavage therefore acts as a kinetic tuner rather than a unidirectional regulator of apoptosis.

### Spatial regulation and substrate reprogramming

Our data suggest that OGA cleavage regulates substrate selection through both conformational remodeling and subcellular redistribution. MD simulations and SAXS indicate that cleaved OGA adopts a more open conformation than intact OGA, likely because cleavage releases the IDR from the catalytic-domain surface surrounding the substrate-binding cleft. By altering substrate access or recognition, this structural rearrangement may contribute to the differential substrate engagement observed in our lysate-based *in vitro* deglycosylation assays. In cells, cleavage also alters OGA localization: cleaved OGA is enriched in the nucleus, whereas intact OGA exhibits greater cytoplasmic localization. Because the nucleus contains a distinct O-GlcNAc proteome, including critical transcription factors and chromatin-remodeling enzymes^45^, this spatial redistribution may provide an additional layer of regulation by determining the substrates accessible to each OGA form within distinct cellular compartments. Intact OGA may support a larger role in cytoplasmic O-GlcNAc homeostasis, whereas the cleaved OGA complex may be preferentially positioned to act on nuclear targets. Together, these findings suggest that cleavage may regulate OGA function through complementary effects on intrinsic OGA-substrate interactions and cellular substrate accessibility. Future studies will be important for identifying these substrates and determining how their deglycosylation influences the apoptotic program.

### Broader implications and future directions

OGA cleavage may also affect pathways beyond direct caspase regulation. Changes in cellular O-GlcNAcylation influence AKT phosphorylation and mitochondrial membrane potential^33,46^, suggesting that altered metabolic and prosurvival signaling may contribute to the accelerated apoptosis observed in both cleavage-deficient and constitutively cleaved OGA models. The reciprocal relationship between OGA processing and caspase activation further suggests a feedback circuit: caspase-3 cleaves OGA, and cleaved OGA may alter the O-GlcNAcylation of proteins that regulate caspase activity. Defining how OGA cleavage influences these processes will provide a more complete understanding of the signaling networks that couple metabolic state to apoptotic commitment.

This regulatory axis may also be relevant to diseases characterized by dysregulated O-GlcNAc signaling or apoptosis. Altered S405 O-GlcNAcylation or D413 cleavage may contribute to apoptotic resistance in chemoresistant cancers or to excessive cell loss in degenerative conditions. Emerging targeted O-GlcNAcylation strategies^47^ may enable selective manipulation of S405 and clarify whether this checkpoint can be exploited therapeutically without broadly disrupting O-GlcNAc homeostasis.

In conclusion, our study establishes OGA as a dynamic integrator of metabolic state and apoptotic signaling. More broadly, these findings show how nutrient-sensitive modification and limited proteolysis can cooperate to redirect enzyme function in space and time. This framework extends beyond OGA and suggests a general mechanism by which cells integrate metabolic sensing with the fundamental decisions between survival and death.

## Data availability

The SAXS data generated during this study are available in the Small Angle Scattering Biological Data Bank (SASBDB) under accession codes SASDZT9 (OGA) and SASDZU9 (caspase-3-cleaved OGA). All other data supporting the findings of this study are available within the article and its Supplementary Information.

## Acknowledgments

The authors acknowledge the Waisman Center Cellular and Molecular Neuroscience Core at the University of Wisconsin-Madison for providing access to the live-cell imaging system and technical support. We thank Jesse Hopkins and Maxwell Watkins for their assistance and guidance with SAXS data collection, processing, and deposition. This research used resources of the Advanced Photon Source, a U.S. Department of Energy (DOE) Office of Science User Facility operated for the DOE Office of Science by Argonne National Laboratory under Contract No. DE-AC02-06CH11357. BioCAT was supported by grant P30 GM138395 from the National Institute of General Medical Sciences of the National Institutes of Health. The content is solely the responsibility of the authors and does not necessarily reflect the official views of the National Institute of General Medical Sciences or the National Institutes of Health.

Figure 7 was created in BioRender. Wang, A. (2026) https://BioRender.com/wr01fc2

## Funding

This study was supported by the National Institutes of Health (NIH) grant R01GM152998 to J.J. and X.H., the University of Wisconsin-Madison Vilas Faculty Mid-Career Investigator Award (J.J.), the Anna Apinis Professorship (J.J.), Vilas Associate Award (X.H.), and the Hirschfelder Professorship fund (X.H.).

## Contributions

Conceptualization: JJ, AW, and DF. Investigation: AW, MY, DF, YL, ZZH. Methodology: AW, MY, DF, YL, ZZH, CWH. Supervision: JJ and XH. Funding acquisition: JJ and XH. Writing - original draft: AW, MY, DF, YL, ZZH. Writing - review & editing: JJ, AW, MY, YL, XH.

## Ethics Declarations

All methods were performed in accordance with the relevant guidelines and regulations. Ethical approval and informed consent were not required, as this study did not involve live vertebrates or human participants.

## Competing interests

The authors declare no competing interests.

## Notes

### Competing Interest Statement

The authors have declared no competing interest.

