## Supplementary material for "OGA cleavage and its O-GlcNAcylation regulate caspase activity and cell-fate decisions during apoptosis": SI

*Corresponding author. Pharmaceutical Sciences Division, School of Pharmacy, University of Wisconsin-Madison, Madison, WI, 53705, USA. Email: jiaoyang.jiang@wisc.edu



**Supplementary Methods**

**Supplementary Figures**

**Figure S1.** SEC-MALS and SAXS analyses of full-length and caspase-3-cleaved OGA.

**Figure S2.** Doxycycline-induced knockdown of endogenous OGA in Flp-In T-REx 293 cells.

**Figure S3.** Expression of wild-type and mutant OGA in Flp-In T-REx 293 cells with endogenous OGA knockdown.

**Figure S4.** In-gel fluorescence analysis of O-GlcNAcylation of OGA-D175N and OGA-D175N/S405A.

**Figure S5.** Doxycycline-induced knockdown of endogenous OGA in HeLa and H1299 cells.

**Figure S6.** OGA cleavage modulates caspase activity in HeLa and H1299 cells during apoptosis.

**Figure S7.** Multiple sequence alignment of OGA homologs generated using Jalview.

**Supplementary Tables**

**Table S1.** Stable cell lines used in this study.

**Table S2.** Primers used in this study.

**Table S3.** Plasmids used in this study.

**Table S4.** Antibodies used in this study.

**Table S5.** Summary of SAXS sample details, data collection parameters, and data analysis.

**Supplementary References**

### Supplementary Methods

#### Cell culture

Human Flp-In T-REx 293 cells (Thermo Fisher Scientific #R71007), HEK293T cells (ATCC #CRL-3216), and HeLa cells (ATCC #CCL-2) were cultured in DMEM (Corning) supplemented with 10% FBS (Sigma-Aldrich), 10 U/mL penicillin, and 10 µg/mL streptomycin at 37 °C with 5% $CO_2$. Human NCI-H1299 cells (ATCC #CRL-5803) were cultured in RPMI-1640 medium (Corning) supplemented with 10% FBS, 10 U/mL penicillin, and 10 µg/mL streptomycin at 37 °C with 5% $CO_2$.

#### Transfection, lentiviral transduction, and stable cell line generation

Transient transfection of Flp-In T-Rex 293 cells was performed using the calcium phosphate transfection method 20-24 h after seeding, as previously reported[1]. Transient transfection of HeLa cells, H1299 cells, and their derived stable cell lines was performed using TransIT X2 reagent (Mirus #MIR 6000) according to the manufacturer’s instructions. Where indicated, cells were treated with doxycycline 24 h after transfection.

Inducible knockdown of endogenous OGA in Flp-In T-Rex 293 cells was generated using a standard second-generation lentiviral system. Briefly, HEK293T cells were co-transfected with pCMV-VSVG, psPAX2, and EZ-Tet-pLKO-shOGA-Puro plasmids using the calcium phosphate transfection method. Secreted virions were collected and used to infect Flp-In T-Rex 293 cells. Positive clones were selected by puromycin treatment, and OGA knockdown efficiency was evaluated following doxycycline induction. Flp-In T-REx 293 stable cell lines with inducible expression of WT OGA or OGA mutants were generated according to the supplier’s instructions. Briefly, pcDNA5/FRT/TO plasmids containing WT OGA, OGA-S405A, OGA-D413A, or OGA-P2A sequences were co-transfected with pOG44 into Flp-In T-REx 293 cells with endogenous OGA knockdown. Positive colonies were selected by hygromycin treatment. Different doxycycline concentrations were tested for each cell line to identify conditions that produced comparable expression levels of exogenous OGA. All stable cell lines used in this study are listed in Table S1.

#### Apoptosis induction

To induce apoptosis, Flp-In T-Rex 293 cells were cultured in serum-free medium for 18 h before treatment with 1.5 µg/mL anti-Fas antibody, clone C236 (Santa Cruz Biotechnology #sc-21730). HeLa and H1299 cells were cultured in serum-free medium for 12 h before treatment with 20 or 10 ng/mL anti-Fas antibody, clone CH11 (Sigma #05-201), respectively. Cells were harvested by scraping, washed with PBS, and stored at -80 °C until use.

#### Plasmids and cloning

The OGA expression plasmid pcDNA5-FRT-TO-Flag-OGA-HA was generated by PCR amplification of human OGA cDNA using primers encoding an N-terminal $Flag_3$ tag (DYKDHDGDYKDHDIDYKDDDDK) and a C-terminal HA tag (YPYDVPDYA), followed by subcloning into the pcDNA5-FRT-TO vector (Addgene #40998). All plasmids encoding OGA mutants were generated by site-directed mutagenesis unless otherwise specified. The sequence identity of all constructs was confirmed by DNA sequencing. All primers and plasmids used in this study are listed in Tables S2 and S3, respectively.

#### Protein expression and purification

Human OGA and mutants were expressed and purified as described previously[2]. Briefly, a plasmid containing the OGA gene inserted into the pET24b vector was transformed into *E. coli* BL21(DE3) competent cells for protein expression. Bacterial cells were cultured in LB medium supplemented with 50 µg/mL kanamycin at 37 °C and 250 rpm. When the $OD_{600}$ reached 0.6-0.8, IPTG was added to a final concentration of 0.3 mM to induce protein expression at 16 °C and 220 rpm for 14 h. Bacterial cells were collected and resuspended in phosphate buffer (20 mM sodium phosphate pH 7.0, 150 mM NaCl) supplemented with 1 mM phenylmethylsulfonyl fluoride (PMSF). The cell suspension was lysed using an EmulsiFlex-C5 ultra-high-pressure cell disruptor (Avestin), followed by clarification by centrifugation. The supernatant was subjected to Ni-NTA affinity chromatography to purify His-tagged OGA protein. The eluted OGA protein was further purified by size-exclusion chromatography using a Superdex 200 Increase 10/300 column (Cytiva) on an ÄKTA FPLC system with phosphate buffer containing 0.5 mM tris (3-hydroxypropyl) phosphine (THP).

Human caspase-3 was expressed and purified similarly. BL21(DE3) cells expressing caspase-3 were cultured in 2x YT medium supplemented with 50 µg/mL kanamycin at 37 °C and 250 rpm until $OD_{600}$ reached 0.6. IPTG was added to a final concentration of 0.25 mM to induce protein expression at 16 °C and 200 rpm for 14 h. Bacterial cells were collected and resuspended in TBS buffer (20 mM Tris pH 8.0, 150 mM NaCl) supplemented with 1 mM PMSF. Cell lysis and Ni-NTA affinity purification were performed as described above. The eluted caspase-3 protein was further purified by size-exclusion chromatography in TBS buffer containing 0.5 mM THP.

#### OGA enzymatic assay

To determine the intrinsic activity of OGA in cell lysates, lysates were desalted into 20 mM Tris pH 7.8, using Zeba Spin desalting columns (Thermo Fisher Scientific #87767) according to the manufacturer’s protocol. Relative enzymatic activity was normalized to the corresponding protein level. Steady-state kinetics of purified full-length and truncated OGA proteins were determined using an established fluorogenic assay with 4-methylumbelliferyl-*N*-acetyl-β-D-glucosaminide (4MU-GlcNAc) as the substrate, as previously reported[3–5]. Standard reactions were performed in a 25 µL volume containing 2 nM enzyme, 10-1200 µM 4MU-GlcNAc, and 0.1 mg/mL BSA in reaction buffer (50 mM $NaH_2PO_4$, pH 6.5, 100 mM NaCl, 0.5 mM THP). Reaction mixtures were incubated at 37 °C for 10 min and quenched by adding 150 µL of 200 mM glycine, pH 10.75. The fluorescence of liberated 4MU was measured using BioTek Synergy H1 Hybrid microplate reader (Agilent) with excitation and emission wavelengths of 360 and 450 nm, respectively. Enzymatic activity was converted to µM/min using a free 4MU standard curve. All analyses were performed in triplicate. Michaelis-Menten kinetic parameters were calculated using Prism 5 software (GraphPad).

#### *In vitro* deglycosylation

Purified full-length OGA (9.75 μM) was incubated in the presence or absence of purified caspase-3 (2 μM) in caspase reaction buffer (50 mM $K_3PO_4$, pH 7.0, 1% sucrose, 10 mM DTT, and 0.2% NP-40) in a final volume of 10 μL. Reactions were incubated on ice for 4 h, with a no-OGA control included in parallel. shOGA Flp-In T-REx 293 cell pellets were lysed using a Dounce homogenizer in TBS buffer (pH 7.5) supplemented with 0.5% NP-40 and 1% protease inhibitor cocktail. For the OGA activity assay, 2 μL of each OGA cleavage reaction was combined with 50 μg of cell lysate and adjusted to a final volume of 10 μL with assay buffer (10 mM $Na_3PO_4$, pH 7.0, 150 mM NaCl, and 0.5% protease inhibitor cocktail). Reactions were performed in triplicate and incubated at 37 °C for 1 h with rotation at 15 rpm. Reactions were terminated by adding SDS sample buffer and analyzed by SDS-PAGE and western blot using the RL2 anti-O-GlcNAc antibody. Total protein loading was assessed using Red Alert™ Western Blot Stain (Fisher Scientific #710783).

#### Luminescent cell viability assay

Cell viability was determined using the CellTiter-Glo 2.0 Luminescent Cell Viability Assay (Promega #G9241) according to the manufacturer’s instructions. Briefly, $1×10^4$ cells in 100 μL medium were seeded into each well of a 96-well plate. After 24 h of doxycycline induction and 18 h of serum starvation, cells were treated with or without 1.5 μg/mL anti-Fas antibody, clone C236 (Santa Cruz Biotechnology #sc-21730) for 24 h. An equal volume of CellTiter-Glo 2.0 reagent was added directly to each well, and plates were incubated at room temperature for 10 min in the dark. Luminescence was measured using a BioTek Synergy H1 Hybrid microplate reader and is presented as relative viability. All analyses were performed in triplicate.

#### Western blot

Cell pellets were lysed in RIPA buffer (50 mM Tris pH 8.0, 150 mM NaCl, 0.2 mM EDTA, 0.1% SDS, 0.5% sodium deoxycholate, and 1% NP-40) supplemented with protease inhibitor cocktail (MilliporeSigma). For detection of O-GlcNAcylation, Thiamet-G was added to the lysis buffer at a final concentration of 10 μM to prevent O-GlcNAc hydrolysis by OGA. Cell debris was removed by centrifugation at 16,000 g for 20 min at 4 °C. Protein concentration was determined using the BCA protein assay kit (Pierce). Cell lysates were separated by SDS-PAGE and transferred onto nitrocellulose membranes using the iBlot system (Life Technologies). Membranes were blocked with 0.9% bovine serum albumin and incubated with primary antibodies overnight at 4 °C. Secondary antibodies were then incubated with the membranes for 1 h at room temperature. Antibodies are listed in Table S4. Blots were developed using ECL substrate (Azure Biosystems), and chemiluminescent signals were detected using a C600 imager (Azure Biosystems). Relative band intensities were quantified using ImageJ. The signal intensity of each target protein was normalized to the corresponding loading control, actin.

#### Immunoprecipitation

For detection of O-GlcNAcylation on OGA, Flp-In T-REx 293 stable cell lines expressing WT OGA or OGA mutants with endogenous OGA knockdown were treated with 10 μM Thiamet-G for 16 h. Cells were washed with ice-cold PBS, collected, and stored at -80 °C until use. Cell pellets were lysed in buffer containing 20 mM Tris, pH 7.5, 150 mM NaCl, 1% NP-40, 1% protease inhibitor cocktail (MilliporeSigma), and 10 μM Thiamet-G. Cell debris was removed by centrifugation at 16,000 g for 20 min at 4 °C. Protein concentration was determined using the BCA protein assay kit. Cell lysates were diluted to 1 μg/μL with PBS containing 10 μM Thiamet-G. Flag-OGA-HA was immunoprecipitated with anti-HA agarose (Thermo Fisher Scientific #26181) according to the manufacturer’s instructions. Lysates were incubated with resin for 16 h at 4 °C with gentle rotation. The resin was washed twice with buffer containing 20 mM Tris, pH 7.5, 150 mM NaCl, and 1% NP-40, followed by two washes with buffer containing 20 mM Tris, pH 7.5, and 150 mM NaCl. Resin-bound proteins were eluted in SDS loading buffer containing 10 mM DTT and subjected to Western blot analysis.

#### Caspase activity assay

Caspase-3, -8, and -9 activities in cell lysates were measured by monitoring the cleavage of their respective fluorogenic substrates, Ac-DEVD-AMC, Ac-IETD-AMC, and Ac-LEHD-AMC, each at a final concentration of 50 μM. Reactions were performed in 100 μL assay buffer containing 50 mM HEPES pH 7.4, 150 mM NaCl, 50 mM KCl, 10 mM $MgCl_2$, 4 mM EDTA, 0.5% NP-40, 4% sucrose, 10 mM DTT, and 1 mM PMSF. Fluorescence was measured using a BioTek Synergy H1 Hybrid microplate reader with excitation and emission wavelengths of 360 and 460 nm, respectively. All analyses were performed in triplicate.

#### *In vitro* glycosylation of OGA and detection by click chemistry and fluorescence gel imaging

Purified OGA-D175N or OGA-D175N/S405A protein at 20 μM was incubated with 3 μM OGT, 2 mM UDP-GlcNAz, 10 mM $MgCl_2$, and 200 U/mL calf intestinal alkaline phosphatase (CIP AP, New England Biolabs #M0290L) in a 10 μL glycosylation reaction containing 20 mM Tris pH 8.0, 150 mM NaCl, and 0.5 mM THP. Reactions were incubated at 37 °C for 15 h. To detect *in vitro* glycosylation of OGA, click chemistry reagents were sequentially added to each sample at final concentrations of 1 mM $CuSO_4$, 0.1 mM Tris[(1-benzyl-1H-1,2,3-triazol-4-yl)methyl]amine (TBTA), 50 μM Fluor 488-alkyne, and 1 mM sodium ascorbate. Reactions were incubated at room temperature (RT) for 1 h in the dark. Samples were boiled with SDS loading buffer at 95 °C for 5 min and separated by SDS-PAGE gel, followed by fluorescence detection and Coomassie Blue staining using an Azure C600 imaging system. For relative quantification, different amounts of free Fluor 488-alkyne were run on the same gel, imaged, and quantified using ImageJ (v1.6.0_24). The levels of O-GlcNAz-modified proteins were normalized to total protein amount and quantified relative to control samples.

#### *In vitro* cleavage of OGA by caspase-3

*In vitro* glycosylation reactions of WT and mutant OGA proteins were performed as described above, except that UDP-GlcNAc was used instead of UDP-GlcNAz as the sugar donor. After incubation at 37 °C for 15 h, 1 μL of each glycosylation reaction was transferred to a new tube containing 100 U active human caspase-3 (VWR #89163-832) in buffer containing 50 mM HEPES pH 7.5, 10 mM DTT, 1% sucrose, and 0.1% NP-40, in a final reaction volume of 10 μL. Samples were incubated at 37 °C for 16 h and separated by SDS-PAGE. OGA cleavage by caspase-3 was assessed by Coomassie Blue staining.

#### Coarse-grained molecular dynamics simulations

The simulated system was based on the $OGA_{cryst}$ crystal structure of the human OGA dimer (PDB 5VVU)[2]. Residues missing from that structure, including the intrinsically disordered region (IDR) (residues 392–553), were built with MODELLER 10.4 (ref. 6), giving a model that spans residues 1–704 of each monomer. Caspase-3-cleaved OGA was generated from the same pipeline by removing the peptide bond between D413 and G414 in both monomers. Both systems were then represented at one bead per residue and simulated with the CALVADOS 3 model[7–9], as implemented in the calvados package[10] on OpenMM 8.2 (ref. 11). Non-ionic interactions were described by the Ashbaugh–Hatch potential with the residue-specific stickiness parameters of the CALVADOS 3 parameter set (cut-off 2.0 nm) and electrostatics by a Debye–Hückel potential (cut-off 4.0 nm), with residue charges assigned at pH 7.0. The dimer was placed in a cubic box with 40 nm edges and propagated by Langevin dynamics at 310 K with a friction coefficient of 0.01 $ps^{-1}$, an ionic strength of 0.19 M and a 10-fs integration time step. The folded domains were maintained by harmonic distance restraints with force constant 700 kJ $mol^{-1}$ $nm^{-2}$. The entire IDR was unrestrained. Each trajectory was simulated for 1.6 µs and three independent replicas were run for each system.

#### High-content live-cell imaging

Flp-In T-Rex 293 stable cell lines expressing WT or mutant OGA with endogenous OGA knockdown were stained with 5 µM CellTrace™ CFSE (Life Technologies #C34554) according to the manufacturer’s instructions. Stained cells were seeded at 13,000 cells per well in CellVis P96-1.5P plates (Fisher Scientific #NC1648269) and incubated at 37 °C for 24 h. OGA knockdown and overexpression were induced with 40 ng/mL doxycycline, followed by incubation for an additional 24 h. Cells were serum-starved in phenol red-free DMEM (Life Technologies #21063029) for 14 h before addition of 1 µL/well Annexin-V Alexa Fluor 647 (Life Technologies #A23204) and BOBO-3 Iodide 570/602 (Life Technologies #B3586) to a final concentration of 150 nM. Apoptosis was induced in each well by treating 100 µL of cell suspension with 2.5 ng of anti-Fas antibody, clone CH11 (Sigma #05-201). Control wells received the same volume of PBS. Triton X-100 at a final concentration of 0.01%, together with anti-Fas treatment, was used as a cell-death control and to establish proper gating for apoptotic markers. Cells were treated for 6 h before imaging on a Molecular Devices Nano High Content Screening System. Multi-wavelength image analysis was performed using MetaXpress Image Analysis software to identify CFSE- and Annexin-V-positive cells undergoing apoptosis. CFSE-, Annexin-V-, and BOBO-3-positive dead cells were excluded from the analysis. Data were collected from four biological replicates, each performed in triplicate, with nine images acquired per well. Percent apoptosis was averaged per well and then averaged across technical replicates for each biological replicate. Average percent apoptosis was compared between WT and mutant OGA-expressing cells with or without anti-Fas-induced apoptosis[12].

#### Immunocytochemistry

Glass coverslips (Fisher Scientific #72290-04) were coated with 0.1% gelatin from bovine skin (Sigma #9000-70-8). After coating, coverslips were seeded with 30,000 HeLa cells. After 18 h, cells were transfected with 0.4 µg pcDNA5 plasmid encoding Flag-OGA-HA, including WT, D413A, or P2A variants, using TransIT-X2 reagent (Fisher Scientific #10766888) according to the manufacturer’s instructions at a 3:1 reagent-to-DNA ratio. The medium was changed 18 h after transfection, and cells were cultured for an additional 24 h. Cells were fixed with an ice-cold acetone:methanol mixture at a 1:1 ratio for 3 min at –20 °C. Cells were washed three times with PBS for 10 min each and permeabilized with 0.5% Triton X-100 in PBS. Cells were then washed five times with 0.1% Triton X-100 in PBS and blocked for 1 h at RT with 1% BSA and 0.1% Triton X-100 in PBS. Cells were incubated with mouse anti-Flag antibody (MilliporeSigma #F1804) and rabbit anti-HA antibody, each diluted 1:500 in blocking buffer, for 18 h at 4 °C. Cells were washed as described above and incubated with goat anti-mouse-IgG-AlexaFluor647 (VWR #102646-860) and goat anti-rabbit-IgG-AlexaFluor488 (Invitrogen #A327311TR), each diluted 1:500 in blocking buffer, for 1 h at RT. Cells were washed again, incubated with Hoechst 33342 (VWR #102989-326) diluted 1:500 in PBS for 30 min at RT, washed with PBS, and mounted onto glass slides using EverBrite Mounting Medium (VWR #76403-886). Cells were imaged using a Nikon A1R confocal microscope. Pearson’s correlation coefficients were determined using the Just Another Colocalization Plugin (JACoP) in Fiji[13].

#### SEC-MALS-SAXS

SAXS was performed at BioCAT, beamline 18ID, at the Advanced Photon Source in Chicago. SAXS was coupled with in-line size-exclusion chromatography (SEC) to separate samples from aggregates and other contaminants, thereby ensuring optimal sample quality. Multiangle light scattering (MALS), dynamic light scattering (DLS), and refractive index (RI) measurements were also performed for additional biophysical characterization (SEC-MALS-SAXS). Samples were loaded onto a Superdex 200 Increase 10/300 GL column (Cytiva) operated using a 1260 Infinity II HPLC system (Agilent Technologies) at a flow rate of 0.5 mL/min. The flow passed sequentially through an Agilent UV detector, a MALS detector and DLS detector (DAWN Helios II, Wyatt Technologies), and an RI detector (Optilab T-rEX, Wyatt Technologies), before entering the SAXS flow cell. The flow cell consisted of a 1.0 mm ID quartz capillary with ~20 µm walls. A coflowing buffer sheath was used to separate the sample from the capillary walls, helping to minimize radiation damage[14]. Scattering intensity was recorded using an Eiger2 XE 9M detector (Dectris) positioned 3.6 m from the sample, providing access to a q range of 0.003-0.42 $Å^{-1}$. Exposures of 0.3 s were acquired every 1 s during elution, and data were reduced using BioXTAS RAW 2.4.1 (ref. [15]). Buffer blanks were generated by averaging regions flanking the elution peak and subsequently subtracted from exposures selected across the elution peak to generate I(q) vs q curves for downstream analyses. Molecular weights and hydrodynamic radii were calculated from MALS and DLS data, respectively, using ASTRA 7 software (Wyatt Technologies). The buffer, autosampler, SEC column, and detectors were maintained at 5 °C.

#### Statistical analysis

Data are presented as mean values with error bars representing standard deviation (s.d.). Statistical significance was assessed using one-tailed or two-tailed paired or unpaired $t$-tests, or one-way ANOVA, as appropriate. A significance threshold of $p < 0.05$ was used. Significance indicators are defined as follows: $*P < 0.05$; $**P < 0.01$; $***P < 0.001$; $****P < 0.0001$. Statistical analyses were performed using Microsoft Excel or GraphPad Prism.

### Supplementary Figures

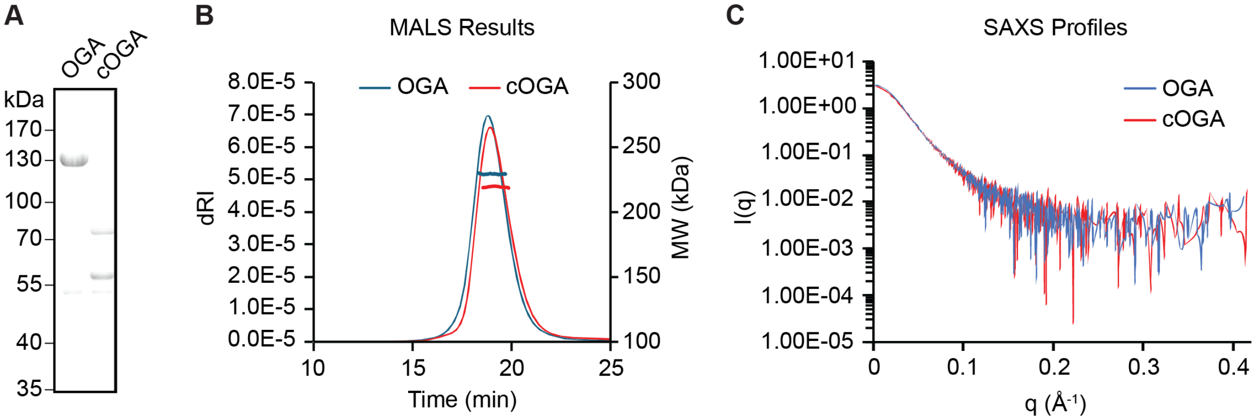


**Figure S1. SEC-MALS and SAXS analyses of full-length and caspase-3-cleaved OGA. (A)** SDS-PAGE analysis of the OGA samples used for SEC-MALS-SAXS. cOGA, caspase-3-cleaved OGA. **(B)** Size-exclusion chromatography coupled with multi-angle light scattering (SEC-MALS) profiles of full-length OGA (blue) and cOGA (red). Differential refractive index (dRI) traces are shown together with the corresponding molecular-weight (MW) distributions across the elution peaks. Both samples eluted as a single major species with comparable absolute MWs, indicating that caspase-3 cleavage does not disrupt the oligomeric state of OGA and that the N- and C-terminal fragments remain associated in solution. **(C)** Small-angle X-ray scattering (SAXS) profiles of full-length OGA (blue) and cOGA (red), plotted as scattering intensity I(q) versus momentum transfer q. The substantial overlap between the scattering curves indicates that cleavage does not markedly alter the overall size or global conformation of OGA in solution. Additional details of the analyses and validation are provided in the Supplemental files, and the derived parameters are summarized in Table S5.

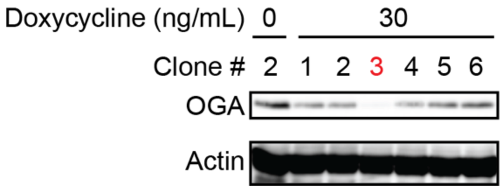


**Figure S2. Doxycycline-induced knockdown of endogenous OGA in Flp-In T-REx 293 cells.** Cells were transduced with lentivirus encoding doxycycline-inducible OGA shRNA and treated with doxycycline (30 ng/mL) for 48 h. Endogenous OGA protein levels were assessed by western blot using an anti-OGA antibody. Actin served as the loading control. The optimal clone is highlighted in red.

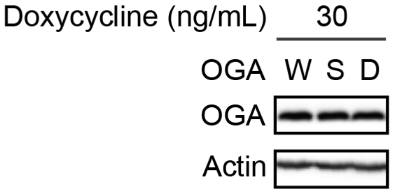


**Figure S3. Expression of wild-type and mutant OGA in Flp-In T-REx 293 cells with endogenous OGA knockdown.** Flp-In T-REx 293 cells expressing wild-type OGA (W), OGA-S405A (S), or OGA-D413A (D) were treated with doxycycline (30 ng/mL) for 48 h. OGA protein levels were analyzed by western blot using an anti-OGA antibody. Actin served as the loading control.

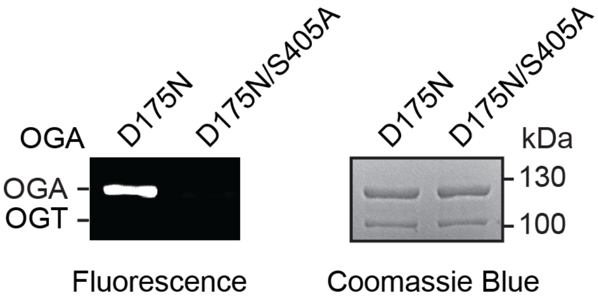


**Figure S4. In-gel fluorescence analysis of O-GlcNAcylation of OGA-D175N and OGA-D175N/S405A.** **Left**: O-GlcNAcylation of the indicated OGA proteins was assessed by in-gel fluorescence. **Right**: Coomassie Blue staining of the same gel served as a loading control.

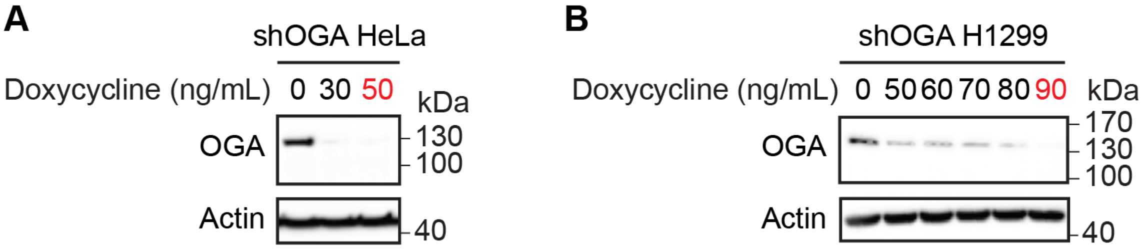


**Figure S5. Doxycycline-induced knockdown of endogenous OGA in HeLa and H1299 cells.** Cells were treated with the indicated concentrations of doxycycline for 24 h. Endogenous OGA protein levels were analyzed by western blot using an anti-OGA antibody with actin used as the loading control. The optimal treatment conditions are highlighted in red.

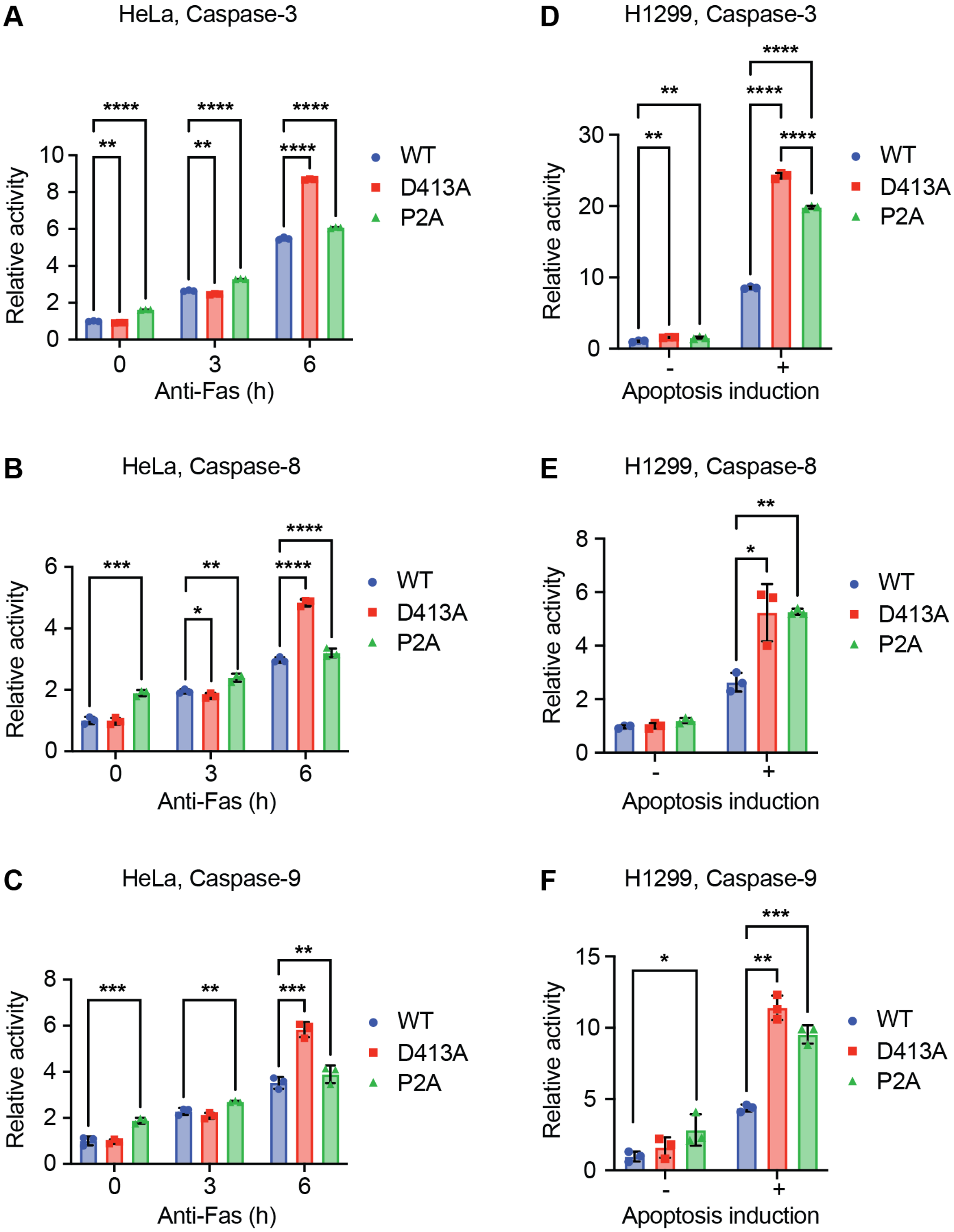


**Figure S6. OGA cleavage modulates caspase activity in HeLa and H1299 cells during apoptosis.** HeLa and H1299 cells with endogenous OGA knockdown were transiently transfected with Flag-OGA-HA, Flag-OGA-D413A-HA, or Flag-OGA-P2A-HA and treated with anti-Fas antibody under serum-starvation conditions. Caspase-3 (**A**, **D**), caspase-8 (**B**, **E**), and caspase-9 (**C**, **F**) activities were measured in the resulting cell lysates using the corresponding substrates Ac-DEVD-AMC, Ac-IETD-AMC, and Ac-LEHD-AMC, respectively. Data are presented as mean ±

s.d. of three independent replicates. *, $P < 0.05$; **, $P < 0.01$; ***, $P < 0.001$; ****, $P < 0.0001$. $P$ values were determined using a one-tailed unpaired Student’s $t$-test.

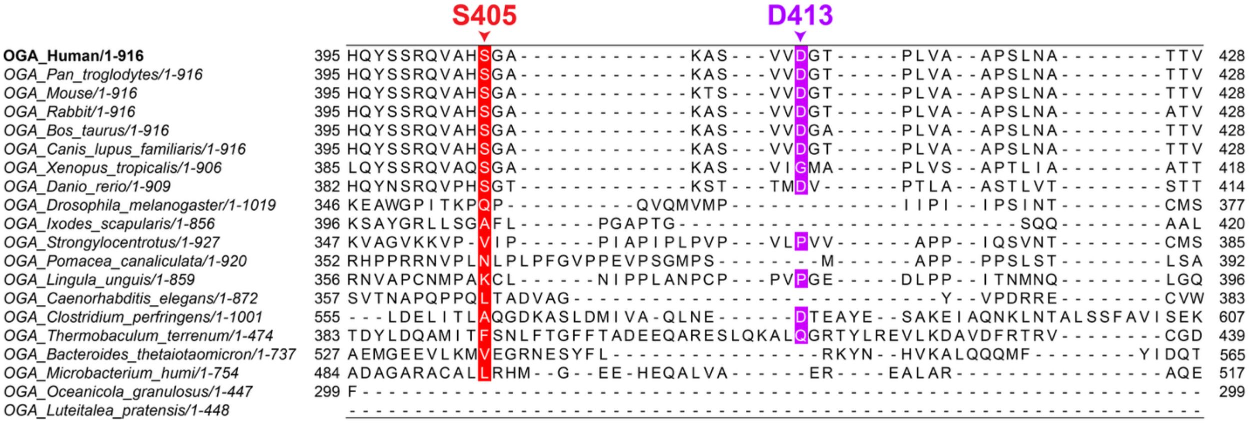


**Figure S7. Multiple sequence alignment of OGA homologs generated using Jalview.** The positions corresponding to the O-GlcNAcylation site S405 and the caspase-3 cleavage site D413 in human OGA are highlighted by red and purple, respectively.

### Supplementary Tables

**Table S1. Stable cell lines used in this study.**

| Stable cell line | Selection antibiotics |
| --- | --- |
| shOGA Flp-In T-REx 293 | Puromycin |
| shOGA HeLa | Puromycin |
| shOGA H1299 | Puromycin |
| Flag-OGA-WT-HA shOGA Flp-In T-REx 293 | Hygromycin, Puromycin |
| Flag-OGA-S405A-HA shOGA Flp-In T-REx 293 | Hygromycin, Puromycin |
| Flag-OGA-D413A-HA shOGA Flp-In T-REx 293 | Hygromycin, Puromycin |
| Flag-OGA-P2A-HA shOGA Flp-In T-REx 293 | Hygromycin, Puromycin |
| Flag-OGA-D175N-HA shOGA Flp-In T-REx 293 | Hygromycin, Puromycin |

**Table S2. Primers used in this study.**

| **Primer** | **Sequence (5’-3’)** |
| --- | --- |
| Primers for shRNA targeting OGA | |
| shOGA_A_fwd | CTAGCGATGGTTGTGGCATTAGTTTATACTAGTTAAACTAAT<br>GCCACAACCATCTTTTTG |
| shOGA_A_rev | AATTCAAAAAGATGGTTGTGGCATTAGTTTAACTAGTATAA<br>ACTAATGCCACAACCATCG |
| shOGA_B_fwd | CTAGCCCCTCAGGTCAGTTGTTTAATTACTAGTATTAAACAA<br>CTGACCTGAGGGTTTTTG |
| shOGA_B_rev | AATTCAAAAACCCTCAGGTCAGTTGTTTAATACTAGTAATTA<br>AACAACTGACCTGAGGGG |
| shOGA_C_fwd | CTAGCGCTGGAACCAAGTTTGCATTTTACTAGTAAATGCAA<br>ACTTGGTTCCAGCTTTTTG |
| shOGA_C_rev | AATTCAAAAAGCTGGAACCAAGTTTGCATTTACTAGTAAAA<br>TGCAAACTTGGTTCCAGCG |
| shOGA_D_fwd | CTAGCGCTTTCATCACTCTAGGATCATACTAGTTGATCCTAG<br>AGTGATGAAAGCTTTTTG |
| shOGA_D_rev | AATTCAAAAAGCTTTCATCACTCTAGGATCAACTAGTATGA<br>TCCTAGAGTGATGAAAGCG |
| Primers for OGA mutation | |
| OGA_D175N_fwd | GTGCAGATCATTTGCTTTGCTTTTTGATAATATAGACCATAA<br>TATGTGTG |
| OGA_D175N_rev | CACACATATTATGGTCTATATTATCAAAAAGCAAAGCAAAT<br>GATCTGCAC |
| OGA_S405A_fwd | TACACTTGCTTTAGCTCCAGCGTGTGCAACTTGCCTACTG |
| OGA_S405A_rev | CAGTAGGCAAGTTGCACACGCTGGAGCTAAAGCAAGTGTA |
| OGA_D413A_fwd | GCAACTAAAGGAGTCCCAGCAACTACACTTGCTTTAG |
| OGA_D413A_rev | CTAAAGCAAGTGTAGTTGCTGGGACTCCTTTAGTTGC |
| Primers for OGA expression in mammalian cells | |
| OGA_Flag_fwd1 | GGTACCATGGACTACAAAGACCATGACGGTGATTATAAAGA<br>TCATGACATCGACTACAAG |
| OGA_Flag_fwd2 | CATGACATCGACTACAAGGATGACGATGACAAGGGCAGCG<br>GAGTGCAGAAGGAGAGTCAA |

| | |
| --- | --- |
| OGA_HA_rev | CTCGAGTCAAGCGTAATCTGGAACGTCATATGGATACAGGC<br>TCCGACCAAGTATAAC |
| XhoI-OGA-413-rev | CCGCTCGAGTTAATCAACTACACTTGCTTT |
| KpnI-OGA-414-fwd | ACGCGGTACCATGGGG ACT CCT TTA GTT GCA GCA |
| KpnI-Flag-OGA-fwd | GGGGTACCATGGACTACAAAGACCATGACGGTGATTATAAA<br>GATCATGACATCGACTACA |
| OGA 413-P2A-rev | CCTGCTTGCTTTAACAGAGAGAAGTTCGTGGCGCCAGAACC<br>ATCAACTACACTTGCTTTA |
| OGA 414-P2A-fwd | TGTTAAAGCAAGCAGGAGACGTGGAAGAAAACCCCGGTCC<br>TGGGACTCCTTTAGTTGCAG |
| XhoI-HA-OGA-rev | CCGCTCGAGTCAAGCGTAATCTGGAACGTCATATGGATACA<br>GGCTCCGACCAAGTATAAC |

**Table S3. Plasmids used in this study.**

| Recombinant DNA construct | Selectable marker |
| --- | --- |
| EZ-Tet-pLKO-Puro-shOGA3266 | Puromycin |
| pcDNA5-FRT-TO-Flag-OGA-HA | Hygromycin |
| pcDNA5-FRT-TO-Flag-OGA-S405A-HA | Hygromycin |
| pcDNA5-FRT-TO-Flag-OGA-D413A-HA | Hygromycin |
| pcDNA5-FRT-TO-Flag-OGA-P2A-HA | Hygromycin |
| pcDNA5-FRT-TO-Flag-OGA-D175N-HA | Hygromycin |
| pcDNA5-FRT-TO-Flag-OGA-D175N/S405A-HA | Hygromycin |
| pET24b-His-OGA | Kanamycin |
| pET28b Caspase-3-His | Kanamycin |

**Table S4. Antibodies used in this study.**

| Antibody | Manufacturer and catalog number |
| --- | --- |
| mouse anti-Flag | Sigma #F1804 |
| mouse anti-HA | Invitrogen #26183 |
| rabbit anti-HA | Proteintech #51064-2-AP |
| goat anti-mouse-IgG-AlexaFluor647 | VWR #102646-860 |
| goat anti-rabbit-IgG-AlexaFluor488 | Invitrogen #A327311TR |
| mouse anti-O-GlcNAc (CTD110.6) | Sigma #MABS1254 |
| mouse anti-O-GlcNAc (RL2) | Invitrogen #MA1-072 |
| mouse anti-OGA | Santa Cruz #sc-376429 |
| mouse anti-OGT | Santa Cruz #sc-74546 |
| mouse anti-Actin | Invitrogen #MA1140 |
| Anti-Fas (C236) | Santa Cruz #sc-21730 |
| Anti-Fas (CH11) | Sigma #05-201 |
| goat anti-mouse IgG HRP | Invitrogen #A16066 |
| goat anti-mouse IgM HRP | Sigma #12-489 |
| goat anti-rabbit IgG HRP | Invitrogen #31460 |

**Table S5. Summary of SAXS sample details, data collection parameters, and data analysis.**

| (*a*) Sample details | | |
| --- | --- | --- |
| Organism | *E. coli* | |
| Source | *Homo sapiens* | |
| | OGA | Caspase-3-cleaved OGA |
| *Scattering particle composition* | | |
| Protein(s) | O60502-1 human OGA full sequence 1-916 with N-terminal T7 tag MASMTGGQQMGRDPNSSSVD- and C-terminal His8 tag -LEHHHHHHHH | O60502-1 human OGA full sequence 1-916 with N-terminal T7 tag MASMTGGQQMGRDPNSSSVD- and C-terminal His8 tag -LEHHHHHHHH, fully cleaved at D413 by caspase 3 |
| *Sample environment/ configuration* | | |
| Solvent composition | 20 mM Tris, 150 mM NaCl, 0.5 mM THP, pH 8.0 | |
| Sample temperature (°C) | 5 | |
| In beam sample cell | Co-flow | |
| *Size Exclusion Chromatography SEC-SAXS* | | |
| Sample injection concentration, mg/mL | 1.1 | 1.1 |
| Sample injection volume, mL | 0.325 | 0.325 |
| SEC column type | Superdex 200 Increase 10/300 GL | |
| SEC flowrate, mL/min | 0.5 | |
| (*b*) SAXS data collection | | |
| Data acquisition/reduction software | BioXTAS RAW | |
| Source/instrument description | BioCAT (Sector 18, APS) | |
| Measured $q$-range ($q_{min} - q_{max}$; $Å^{-1}$) | 0.0027 to 0.42 | |
| Exposure time (s), exposure period (s). | 0.3 s exposure during every 1.0 s | |
| Additional relevant details | Buffer range frame 406 to 542, 2141 to 2271. EFA deconvolution method used to extract clean data profile. EFA data range frame 1000 to 1800, three components range 1036 to 1269, 1132 to 1525, and 1280 to 1774. Component 1132 to 1525 is the expected profile. | Buffer range frame 700 to 800 and 2100 to 2200. EFA deconvolution method used to extract clean data profile. EFA data range frame 1000 to 1700, three components range 1029 to 1227, 1120 to 1541, and 1450 to 1692. Component 1120 to 1541 is the expected profile. |
| (*c*) SAXS-derived structural parameters | | |

| Methods/Software | BioXTAS RAW | |
| --- | --- | --- |
| *Guinier Analysis* | OGA | Caspase-3-cleaved OGA |
| $I(0) \pm s$ (a.u.) | 3.16 ± 0.004 | 2.94 ± 0.004 |
| $R_g \pm s$ (Å) | 57.28 ± 0.13 | 57.23 ± 0.12 |
| $min < qR_g < max$ limit | 0.152 to 1.298 | 0.152 to 1.346 |
| Linear fit assessment ($\chi^2$) | 0.996 | 0.995 |
| *PDDF/P(r) analysis* | | |
| $I(0) \pm s$ (a.u.) | 3.18 ± 0.006 | 2.98 ± 0.006 |
| $R_g \pm s$ (Å) | 59.01 ± 0.20 | 61.29 ± 0.35 |
| $d_{max}$ (Å) | 219 | 271 |
| $q$-range ($Å^{-1}$) | 0.0027 to 0.4157 | 0.0027 to 0.4157 |
| $P(r)$ fit assessment ($\chi^2$) | 0.729 | 1.202 |
| (*d*) Scattering particle size | | |
| Methods/Software | BioXTAS RAW and ASTRA 7 software (Wyatt) | |
| | OGA | Caspase-3-cleaved OGA |
| *Volume estimates* | | |
| Porod volume, $V_p$ ($Å^3$) | 407000 | 383000 |
| *Molecular weight (M) estimates (kDa)* | | |
| From chemical composition | 212 | 212 |
| From SAXS, concentration independent method ($V_p$) | 288.3 | 263.6 |
| From SAXS-independent measure (MALS) | 229 | 219 |
| (*e*) Data and model deposition | | |
| | OGA | Caspase-3-cleaved OGA |
| SASBDB IDs | SASDZT9 | SASDZU9 |
